# Abundant organellar DNA in angiosperm nuclear genomes, but little evidence of functional gene acquisition

**DOI:** 10.64898/2026.12.08.772299

**Authors:** Aure Kylmänen, Toni I. Gossmann

## Abstract

Plant nuclear genomes contain abundant sequence derived from plastid and mitochondrial DNA, yet how this sequence is distributed across angiosperm diversity, and whether it contributes functional nuclear genes, remains unclear. Because angiosperm organellar and nuclear genes largely share the same genetic code, these copies could in principle become functional without overcoming a genetic-code barrier. We characterised nuclear plastid (NUPT) and mitochondrial (NUMT) DNA across 537 angiosperm genomes spanning most major lineages, and followed copies of organellar coding sequence from integration through persistence to evidence of nuclear function. We identified 1,036,305 NUPTs and 987,201 NUMTs, whose content scaled with nuclear genome size. NUMT content showed strong phylogenetic structure that was robust to assembly quality, whereas NUPT content did not. Only 1.13% of NUPTs and 0.31% of NUMTs contained organellar coding sequence, and representation of donor genes was strongly predicted by gene length, more so for plastid than for mitochondrial genes. Once diverged, however, coding-derived copies from both organelles showed similar signatures of constraint: *ω* was significantly below one in 38.3% of plastid- and 32.3% of mitochondrial-derived copies tested, with no evidence of positive selection. Independent evidence of recruitment was rare: junction-spanning RNA-seq reads supported transcription from the nuclear context at eight loci, representing five independent integrations. Donor-genome architecture thus shapes which sequences are found in the nucleus but not their detectable fate there. Despite abundant organellar DNA in nuclear genomes, few insertions show evidence of becoming established nuclear genes, suggesting that constraints after integration, rather than the supply of organellar DNA, limit this route to genomic innovation.

## Introduction

Gene duplication is a major source of evolutionary innovation: additional gene copies may diverge, acquire new functions or, most often, be lost (Gossmann and Schmid 2011; Birchler and Yang 2022; Cisneros et al. 2026). In plants, additional copies of genetic material also arise through the movement of DNA between the plastid, mitochondrial and nuclear genomes. Plastids and mitochondria retain reduced genomes of bacterial ancestry, and the transfer of their genes to the nucleus during eukaryotic evolution gave rise to most of the nuclear genes that now encode organellar proteins (Timmis et al. 2004; Kleine et al. 2009; Leister and Kleine 2011). Because the organellar original usually remains in place, organelle-to-nucleus DNA transfer initially generates an additional copy of genetic material in a different genomic compartment. Unlike conventional gene duplication, however, this does not automatically create a functional duplicate. Transferred organellar sequences enter a different regulatory environment and may require substantial modifications before becoming functional. In angiosperms, the largely shared genetic code of nuclear and organellar genomes removes one potential barrier to gene establishment, although organelle-specific RNA editing, nuclear gene regulation and protein targeting remain substantial challenges. Whether this continuous supply of coding sequences contributes to the evolution of new nuclear genes is therefore central to understanding the long-term evolutionary consequences of endosymbiotic DNA transfer.

Organelle-to-nucleus DNA transfer has not ceased. Nuclear plastid DNA (NUPTs) and nuclear mitochondrial DNA (NUMTs) have been identified across diverse plant genomes (Blanchard and Schmidt 1995; Richly and Leister 2004), and experimental studies have linked their integration to the repair of nuclear double-strand breaks, including non-homologous end joining (Lloyd and Timmis 2011; Gonzalez-Duran et al. 2025). Comparative analyses have revealed continuous production and extensive turnover of these insertions in the *Triticum/Aegilops* complex (Zhang et al. 2023), in *Oryza* (Gong et al. 2025) and in cotton (Kong et al. 2025), while broader surveys of NUPTs have documented substantial variation among species and both continuous and episodic formation (Yoshida et al. 2013; Marczuk-Rojas et al. 2025). Organelle-derived DNA is thus a dynamic component of plant nuclear genomes rather than solely a remnant of ancient transfer (Carretero-Paulet et al. 2026). Although the widespread integration of organellar DNA is well established, its contribution to long-term nuclear gene evolution remains much less understood.

Integration, evolutionary persistence and functional establishment are distinct outcomes. Large recent insertions in *Arabidopsis* and rice comprise both relatively intact organellar DNA and rearranged fragments that subsequently accumulate point mutations, shifts in base composition and deletions (Noutsos et al. 2005). Much of this material is therefore expected to undergo progressive fragmentation and decay (Bock and Timmis 2008; Bock 2017). Neither a 131 kb rice NUPT nor a 262 kb *Arabidopsis* NUMT showed evidence of purifying selection despite their high similarity to the corresponding organellar sequences (Huang et al. 2005), illustrating that sequence conservation following recent transfer cannot itself be interpreted as evidence of evolutionary constraint. Even among more divergent copies, signatures of constraint can be difficult to attribute. Because the donor gene is itself subject to purifying selection, comparisons between an insertion and its organellar source, or along evolutionary lineages that include substitutions predating integration, may reflect constraint inherited from the organelle rather than selection acting in the nucleus. Similarly, nuclear gene annotations are not necessarily independent evidence of functionality, as homology-based prediction pipelines may annotate intact organellar reading frames as nuclear genes. Establishing the evolutionary fate of transferred coding sequences therefore requires distinguishing sequence conservation inherited from the organellar donor from selection acting after nuclear integration, together with independent evidence that transferred sequences have become incorporated into nuclear transcriptional or coding units.

Functional gene transfer requires more than physical integration. A transferred coding sequence must remain intact and acquire nuclear regulatory elements and, for organelle-targeted products, appropriate targeting information (Bock and Timmis 2008; Lloyd and Timmis 2011; Bock 2017). Experimental reconstruction in tobacco demonstrated that expression of a transferred plastid gene depended on the acquisition of suitable nuclear regulatory elements (Stegemann and Bock 2006). That successful functional transfer is possible is demonstrated by the repeated transfer of mitochondrial *rps10* across angiosperms (Adams et al. 2000), by transfers of *sdh3* and *sdh4* (Choi et al. 2006) and *rps19* (Atluri et al. 2015), and by transfer of the plastid gene *rpl22* (Gantt et al. 1991). These individually documented cases establish that organellar genes can become functional components of the nuclear genome, but provide little indication of how frequently such transitions occur across plant evolution. Moreover, transferred sequences might contribute to nuclear gene innovation without replacing an entire organellar gene, for example through incorporation into existing nuclear coding or regulatory regions. Whether the extensive accumulation of organelle-derived DNA provides a substantial source of such evolutionary innovation therefore remains unresolved.

Here, we investigate the long-term evolutionary consequences of organelle-to-nucleus DNA transfer across 537 angiosperm genomes. By comparing plastid- and mitochondrial-derived sequences within a common analytical framework, we examine whether the extensive acquisition of organellar DNA provides a substantial source of nuclear gene innovation. These two donor genomes differ markedly in their evolutionary properties. Plastid genomes are generally compact, gene-dense and conserved, whereas plant mitochondrial genomes are large, variable, largely non-coding and frequently rearranged (Palmer 1990; Smith and Keeling 2015). They also differ in substitution rates (Wolfe et al. 1987; Drouin et al. 2008; Cho et al. 2004; Mower et al. 2007), while organelle abundance may influence opportunities for transfer (Smith et al. 2011), and their nuclear insertions differ in abundance, age and genomic distribution (Michalovova et al. 2013; Yoshida et al. 2013). We quantify plastid- and mitochondrial-derived nuclear DNA, identify insertions containing organellar coding sequences, and investigate the evolutionary divergence and potential establishment of these copies using sequence-based analyses and transcriptomic evidence. Our results reveal a striking disconnect between DNA acquisition and long-term evolutionary innovation. Although organelle-derived sequences are widespread and coding fragments can persist and diverge within nuclear genomes, convincing evidence for their establishment as independently functioning nuclear genes remains extremely limited. These findings suggest that the evolutionary consequences of acquiring genetic material are constrained primarily by processes following integration, rather than by the availability of transferable DNA itself.

## Results

### Organelle-to-nucleus DNA transfer is widespread across angiosperms

#### NUMTs and NUPTs are widespread but unequally represented

To investigate the extent of organelle-to-nucleus DNA transfer across flowering plants, we analysed 537 angiosperm genomes spanning 44 orders and 116 families, representing all major angiosperm lineages (Supplementary Table S1). Using a previously established approach for detecting organelle-derived nuclear sequences (Vendrami et al. 2022; Chen et al. 2025; Kylmänen et al. 2026), we identified more than two million insertions, comprising 987,201 nuclear mitochondrial sequences (NUMTs) and 1,036,305 nuclear plastid sequences (NUPTs). Together, these accounted for 3,605 Mb and 1,930 Mb of nuclear DNA, respectively (Supplementary Table S2). Insertion abundance varied considerably among species, with particularly high numbers in *Eruca vesicaria* (503,160 NUPTs) and *Allium sativum* (235,973 NUMTs). The exceptionally high NUPT count in *E. vesicaria* was associated with its highly fragmented assembly, comprising approximately one million predominantly short sequences. Despite these extremes, NUMTs and NUPTs occurred at comparable frequencies across species (median 633 and 660 insertions, respectively), although NUMTs contributed more nuclear sequence overall (median 1,094 versus 792 kb per species).

#### Organelle-derived sequence content scales with nuclear genome size

The total amount of organelle-derived DNA increased with nuclear genome size, approximately proportionally for NUMTs (slope = 0.901; *P* = 0.14 against isometry) and slightly less than proportionally for NUPTs (slope = 0.863; *P* = 0.034; PGLS; Supplementary Table S3). Consequently, the proportion of the nuclear genome occupied by NUPTs decreased slightly with increasing genome size (slope = *−*0.137, *P* = 0.034; Figure 1b), whereas the corresponding proportion of NUMTs remained relatively constant (slope = *−*0.099, *P* = 0.14; Figure 1a). Donor genome size was also associated with the accumulation of organelle-derived sequences. NUMT content increased approximately proportionally with mitochondrial genome size (slope = 0.823, *P <* 0.001; Figure 1c), independently of nuclear genome size. In contrast, the relationship between NUPT content and plastid genome size was weaker (slope = 1.37, *P* = 0.039; Figure 1d), sensitive to phylogenetic correction, and no longer significant after accounting for nuclear genome size (*P* = 0.072). This relationship was further complicated by six parasitic species with substantially reduced plastid genomes, whose exclusion strengthened the association (slope = 2.86, *P* = 0.003). Together, these results indicate that nuclear genome size is a major correlate of organelle-derived DNA accumulation, while the contribution of donor genome size differs between mitochondria and plastids.

**Figure 1:**
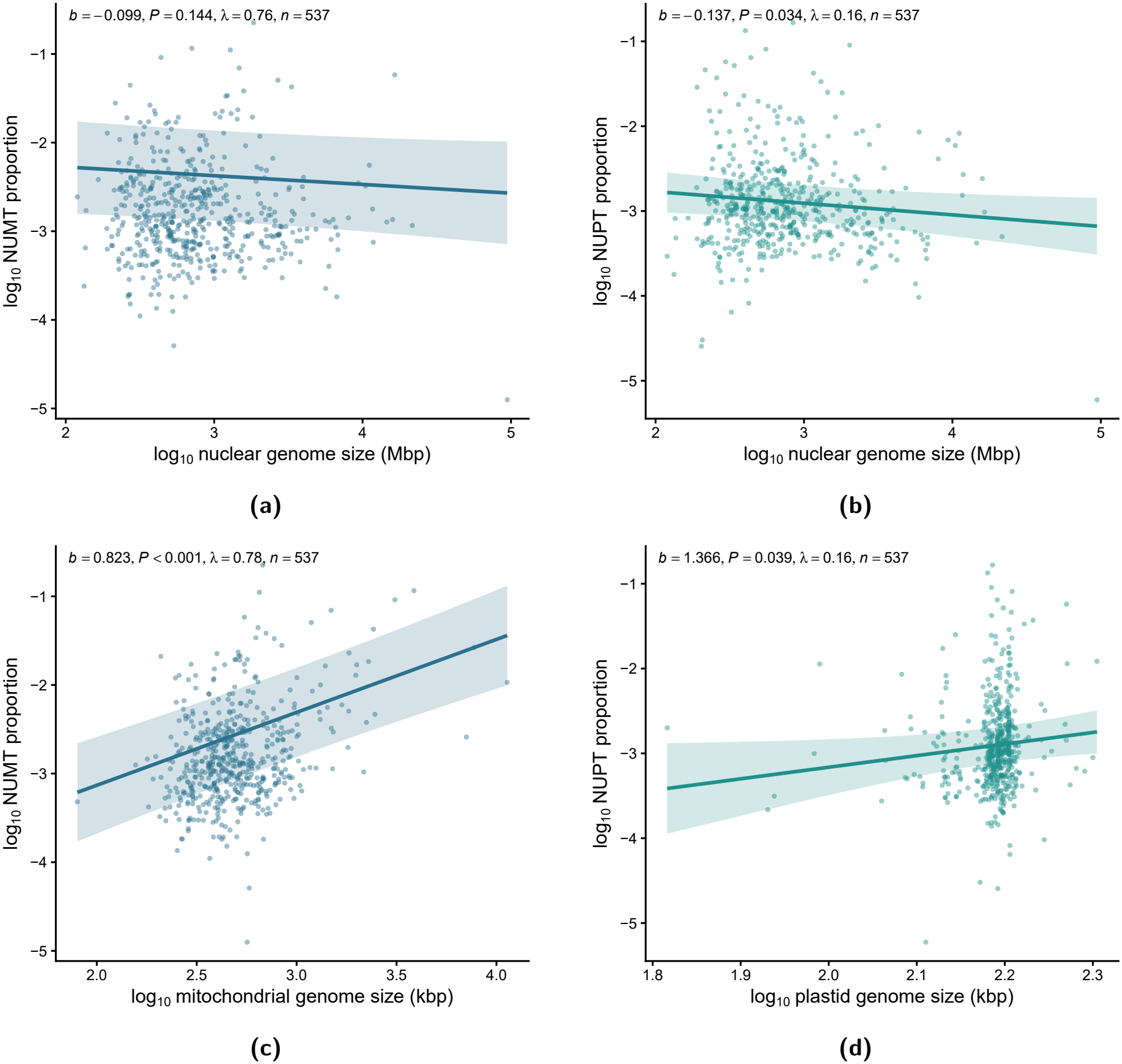
Relationships between organelle-derived nuclear DNA content and genome size across 537 angiosperms. Proportion of the nuclear genome occupied by mitochondrial-derived (NUMT) and plastid-derived (NUPT) sequences in relation to (a,b) nuclear genome size and (c,d) the corresponding organellar genome size. Panels (a,c) show NUMTs and panels (b,d) show NUPTs. All axes are `log`_10_-scaled, with each point representing one species. Lines indicate phylogenetic generalised least-squares (PGLS) regressions with 95% confidence bands. Regression slopes, *P*-values, Pagel’s *λ* and sample sizes (*n*) are indicated in each panel. The relationship between plastid genome size and NUPT content (d) is influenced by parasitic species with reduced plastid genomes and the limited variation in plastid genome size among non-parasitic angiosperms.

#### Transfer abundance is phylogenetically structured and correlated between organelles

We next asked whether variation in organelle-derived sequence content was structured across species and shared between the two insertion classes. NUMT abundance showed strong phylogenetic structure (Pagel’s *λ* = 0.785, Blomberg’s *K* = 0.367; both *P ≤* 0.001), whereas NUPT abundance showed only weak structure (*λ* = 0.218, not significantly different from zero, *P* = 0.12; *K* = 0.129, *P* = 0.001; Figure 2; Supplementary Table S4). NUMT signal was robust to restricting the analysis to chromosome-scale assemblies, whereas NUPT signal was sensitive to assembly quality. NUMT and NUPT content was positively correlated across species, both as a proportion of the nuclear assembly (slope = 0.697, *P <* 0.001) and as absolute insertion length (slope = 0.785, *P <* 0.001; Supplementary Fig. S1; Supplementary Table S3), indicating that species with more mitochondrial-derived sequence tended also to contain more plastid-derived sequence. The relative balance of NUMT and NUPT content varied substantially among species and showed strong phylogenetic structure (*λ* = 0.658, *K* = 0.263; Supplementary Table S4).

**Figure 2:**
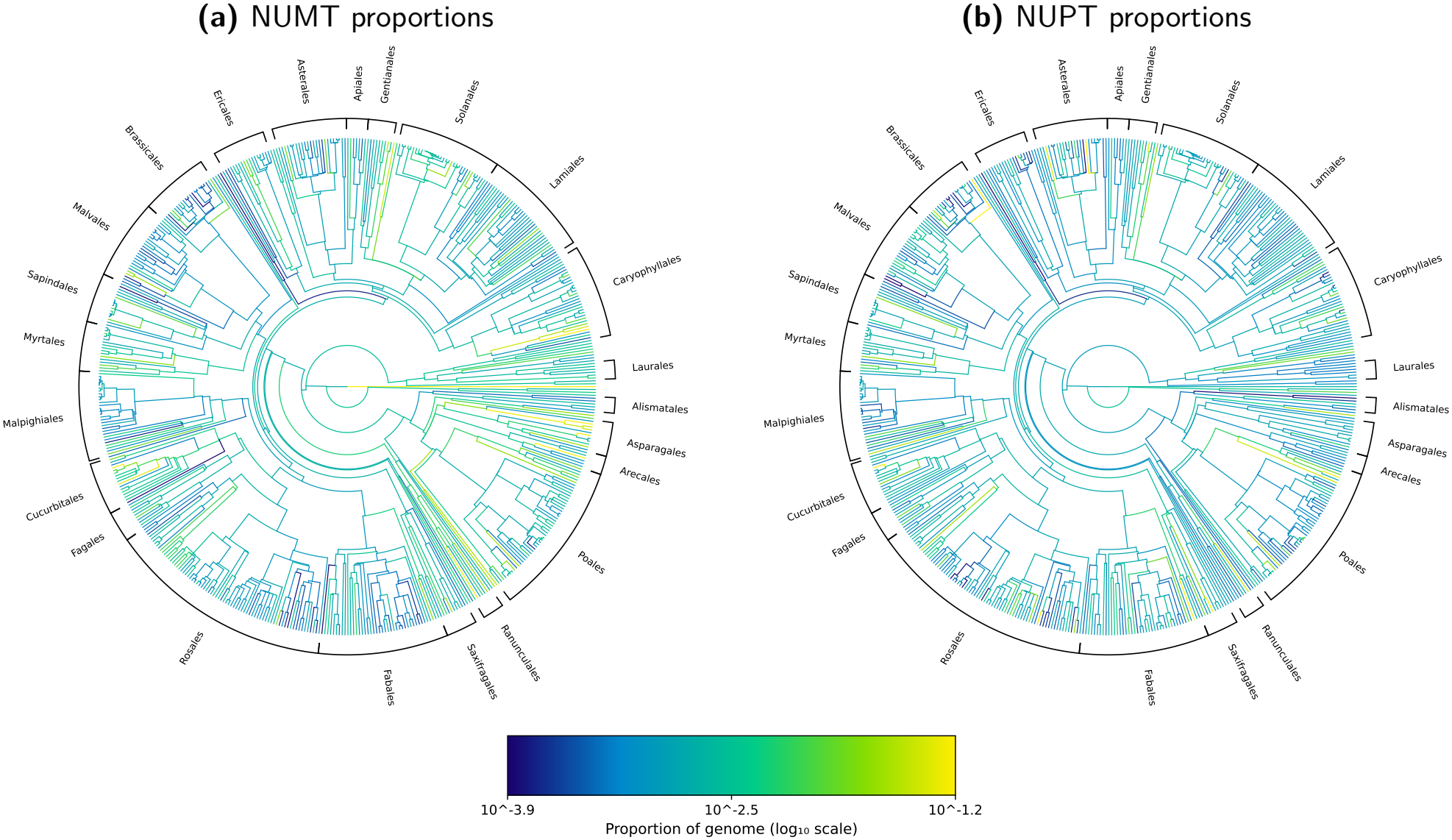
Phylogenetic distribution of nuclear-integrated organellar DNA across 537 angiosperm genomes. Fan phylogenies of the same species set, with branches coloured by the proportion of the nuclear assembly occupied by merged (a) NUMT and (b) NUPT insertions (`log`_10_ scale). Both panels share the colour key below, which is truncated at the 1st and 99th percentiles (10^−3.9^ to 10^−1.2^); values outside this range are shown in the end colours.

Part of this correlation reflects sequence shared between the two classes: plant mitochondrial genomes contain plastid-derived regions (Wang et al. 2007; Sloan and Wu 2014), so nuclear copies of these regions are detected by both queries (per species, a median of 12.8% of NUPT and 9.7% of NUMT sequence). Restricting both classes to sequence detected by only one query weakened the correlation (slope 0.42 versus 0.70) but did not change the direction of any comparative result (Supplementary Note S1; Supplementary Table S5).

Assembly quality did not explain these patterns. NUMT content was independent of assembly contiguity, NUPT content increased slightly with the number of scaffolds, and the phylogenetic signal of both classes changed little after conditioning on contiguity or restricting the analysis to chromosome-scale assemblies (NUMT *λ* 0.785 to 0.804, NUPT 0.218 to 0.301; Supplementary Note S2; Supplementary Table S6). Short-read assemblies contained smaller fractions of near-identical (*≥*99%) and long (*≥*5 kb) insertions, consistent with such insertions being difficult to resolve from short reads, but their total NUPT and NUMT content did not differ from that of long-read assemblies once contiguity was taken into account (Supplementary Table S7).

### Coding-derived insertions frequently show evidence of evolutionary constraint

#### Coding sequences represent a small fraction of organelle-to-nucleus transfer

Having established that organelle-derived sequences are widespread across angiosperm nuclear genomes, we next asked how much of the transferred sequence contains identifiable organellar protein-coding sequence. This distinction is particularly relevant for plant mitochondria, whose genomes are relatively gene-poor and contain large amounts of non-coding sequence, while their protein-coding genes use a genetic code largely compatible with nuclear translation. Widespread mitochondrial DNA transfer therefore need not imply frequent gene transfer, but transferred coding sequences may nevertheless provide potential substrates for nuclear retention and recruitment. Only a small fraction of insertions contained organellar coding sequence. We identified 11,731 coding NUPTs (cNUPTs) and 3,013 coding NUMTs (cNUMTs), 1.13% and 0.31% of all detected insertions in each class (Table 1). A smaller share of cNUMTs than cNUPTs was diverged (*K_S_ >* 0.1; 5.9% versus 10.9%; Fisher’s exact test, odds ratio 0.51, *P* = 3.2 *×* 10*^−^*^18^). This difference reflects a single assembly: 1,953 cNUMTs, almost all of them recent, derive from five unannotated open reading frames of the *Eruca vesicaria* mitogenome; without them, 15.9% of cNUMTs were diverged.

**Table 1:** Organelle-derived nuclear sequences across 537 angiosperm species. Successive subsets from detected insertions to sequences under purifying selection. Coding analyses include species with annotated donor genomes (529 plastid; 506 mitochondrial). *n*, number of insertions; percentages are relative to the preceding row; *K_S_*, synonymous substitutions per synonymous site. 1,953 cNUMTs derive from five unannotated open reading frames in *Eruca vesicaria*.

|  | **Mitochondrial** |  | **Plastid** |  |
| **Category** | *n* | **%** | *n* | **%** |
|---|---|---|---|---|
| All merged insertions | 987,201 | — | 1,036,305 | — |
| containing organellar coding sequence | 3,013 | 0.31 | 11,731 | 1.13 |
| diverged (*K<sub>S</sub>* > 0.1) | 177 | 5.9 | 1,281 | 10.9 |
| unique after collapsing identical copies | 152 | 85.9 | 1,185 | 92.5 |
| with *K<sub>a</sub>*/*K<sub>s</sub>* significantly below one<sup>a</sup> | 92 | 63.4 | 640 | 54.1 |

<sup>a</sup> Percentage of copies that could be tested (145 dcNUMTs, 1,182 dcNUPTs); copies identical to the donor at the amino-acid level cannot be tested.

Coding-derived insertion frequency was strongly associated with gene length in both organelles, with longer genes represented by more nuclear insertions. This relationship was stronger for plastid than mitochondrial genes (Spearman *r* = 0.971, *n* = 55 genes versus *r* = 0.752, *n* = 30; Fisher’s *z* = 4.74, *P* = 2.1 *×* 10*^−^*^6^). Longer genes were also detected as nuclear insertions in more species (*r* = 0.971 versus 0.707; *z* = 5.18, *P* = 2.3 *×* 10*^−^*^7^; Supplementary Table S8), indicating that the relationship was not driven simply by repeated insertions within a small number of species. Gene length therefore explains much of the variation in coding-derived insertion frequency, particularly for plastid genes. The weaker relationship for mitochondrial genes suggests that additional features of mitochondrial genome architecture contribute to which coding sequences are transferred.

#### Diverged coding-derived insertions show evidence of purifying selection

To examine the evolutionary fate of coding-derived insertions, we focused on copies that had accumulated sufficient divergence from their organellar donor (*K_S_ >* 0.1). This excluded recently transferred sequences with little power to detect selection and retained 1,281 dcNUPTs and 177 dcNUMTs (Figure 3). After collapsing identical copies within species, 1,185 dcNUPTs and 152 dcNUMTs remained for analysis.

**Figure 3:**
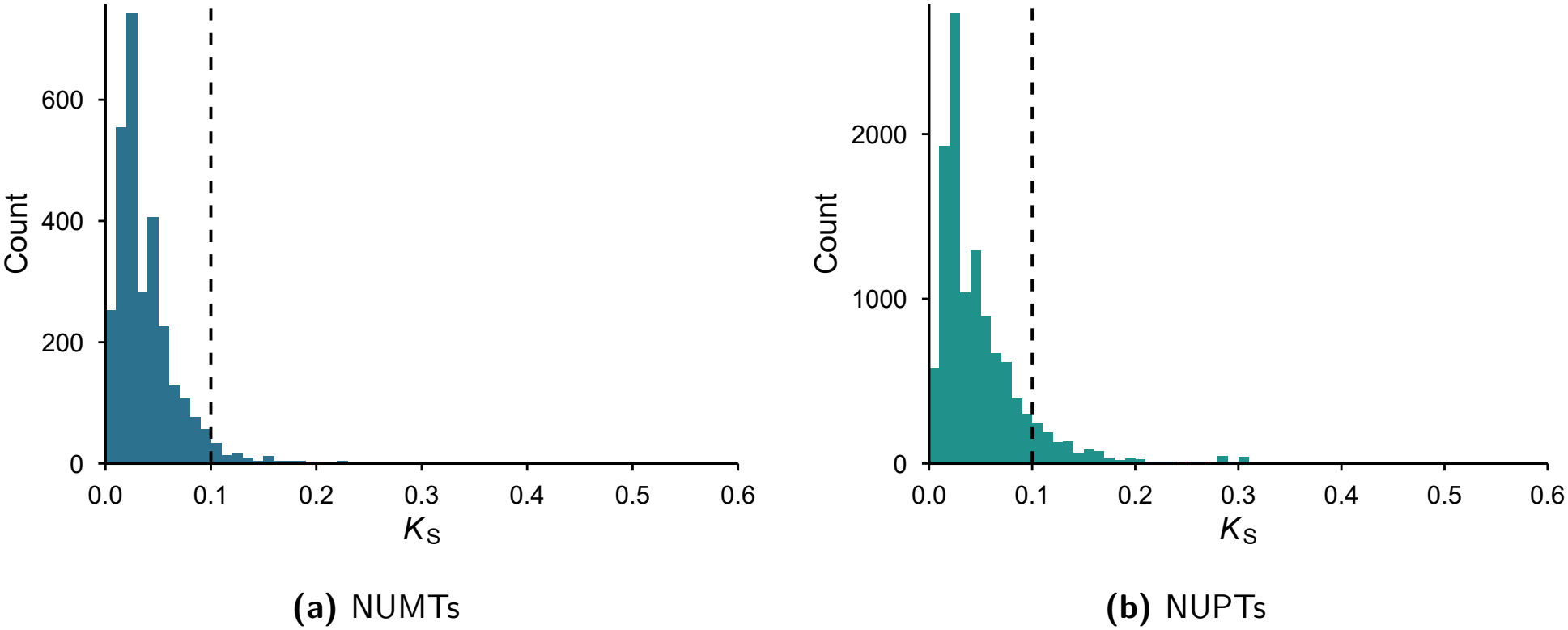
Distribution of *K_S_* values for coding NUPTs and NUMTs across angiosperms. Dashed line indicates *K_S_*= 0.1 threshold used to define diverged coding insertions (dcNUxTs). Values above 0.6 excluded from the plot.

Pairwise comparisons with the corresponding organellar genes revealed *K_a_/K_s_* significantly below one for 640 of 1,182 dcNUPTs (54.1%) and 92 of 145 dcNUMTs (63.4%; Table 2) among copies that could be tested, that is, for which `KaKs_Calculator` returned a test of *K_a_/K_s_* against one. dcNUMTs slightly more often had *K_a_/K_s_* significantly below one (Fisher’s exact test *P* = 0.034) and had slightly lower *K_a_/K_s_* (median 0.34 versus 0.38; Mann–Whitney *P* = 0.0082, rank-biserial *r* = *−*0.13). Both differences were small and rested on few insertions. Eight dcNUMTs were fragments of one unannotated open reading frame (*orf636*) on contigs of at most 236 bp in *Eruca vesicaria*, all with *K_a_/K_s_*= 0; seven of them carried no amino-acid change relative to the donor, so that no test could be performed. Restricted to testable insertions, *K_a_/K_s_* did not differ (*P* = 0.069). Most of the remaining difference came from nuclear copies of the plastid gene *atpA* assigned to *atp1* (Supplementary Note S3); without them, the two classes did not differ (53.1% versus 54.1%, *P* = 0.84; *K_a_/K_s_ P* = 0.62). Eleven diverged copies had *K_a_/K_s_≥* 1 (nine dcNUPTs and two dcNUMTs), none significantly (minimum *q* = 0.35). Pairwise *K_a_/K_s_* combines divergence on the nuclear and on the organellar lineage, and the organellar lineage evolves under strong constraint, so its neutral expectation lies somewhat below one (approximately 0.85–0.95). The observed medians lie well below this range, but pairwise comparisons cannot attribute the constraint to the nuclear copy itself.

**Table 2:** Selection on diverged coding-derived nuclear insertions. Pairwise tests compare insertions with their organellar donor (1,182 testable dcNUPTs, 145 dcNUMTs), whereas branch models test selection along the nuclear insertion lineage (46 clusters and 523 singletons for dcNUPTs; 7 and 68 for dcNUMTs). Percentages are relative to the tested units in each column.

|  | **dcNUPTs** |  | **dcNUMTs** |  |
|---|---|---|---|---|
| **Pairwise donor comparison** | *n* **(%)** |  | *n* **(%)** |  |
| Purifying selection | 640 (54.1) |  | 92 (63.4) |  |
| Positive selection | 0 (0) |  | 0 (0) |  |
| Median *K<sub>a</sub>*/*K<sub>s</sub>* | 0.378 |  | 0.336 |  |
| **Branch-model analysis** | **Clusters** | **Singletons** | **Clusters** | **Singletons** |
| Purifying selection | 16 (34.8) | 202 (38.6) | 2 (28.6) | 25 (36.8) |
| Positive selection | 0 | 0 | 0 | 0 |
| Median foreground *ω* | 0.283 |  | 0.381 |  |

We therefore used branch models to estimate *ω* along the branches leading to the insertions. *ω* was significantly below one in 218 of 569 dcNUPT clusters and singletons (38.3%) and 27 of 75 dcNUMT clusters and singletons (36.0%; Fisher’s exact test *P* = 0.80), with median foreground *ω* values of 0.283 and 0.381, respectively (Table 2; Supplementary Note S4). No significant evidence of positive selection was detected. Thus, both analyses show signatures of constraint in a substantial subset of diverged coding-derived insertions, although for singletons the tested branch also spans organellar evolution before integration, so part of this signal may be inherited from the donor gene. The small difference between plastid- and mitochondrial-derived copies in the pairwise comparisons was not seen in the branch models.

### Evidence for functional nuclear recruitment is limited

#### Gene-level properties provide little evidence for preferential recruitment

Neither gene length nor the number of coding insertions or species contributing them was associated with the proportion of insertions that had diverged from the donor or showed significant purifying selection (plastid genes: *r* = 0.21, *P* = 0.21, *n* = 39; mitochondrial genes: *r* = 0.27, *P* = 0.28, *n* = 18). Genes that produced more coding insertions than expected from their length did not have a higher proportion of diverged copies under selection, either among plastid genes (*r* = 0.03, permutation *P* = 0.87, *n* = 39) or among mitochondrial genes (*r* = 0.35, permutation *P* = 0.16, *n* = 18), and the two correlations did not differ (*z* = *−*1.10, *P* = 0.27).

#### Gene annotations provide limited independent evidence for recruitment

Of the 476 dcNUxTs in assemblies with gene annotation (424 dcNUPTs and 52 dcNUMTs), 115 lay within an annotated gene: 50 only in introns, 22 within multi-exon gene models, 13 within single-exon models, 15 in models whose annotation named the donor gene, 10 in pseudogenes and 5 on scaffolds that also carry annotated organellar genes. Most multi-exon annotations provided little independent evidence of recruitment: 19 of 22 were annotated as “hypothetical protein” with locus tags characteristic of *ab initio* predictions, and the insertion itself accounted for 2–66% of the annotated gene span. dcNUPTs overlapped coding sequence slightly more often than expected from random placement within scaffolds (28 observed versus 17.0 expected; *P* = 0.012). This excess depended on six dcNUPTs on scaffolds that also carry annotated organellar genes, where an insertion overlaps an organellar gene model rather than a nuclear one; without them, overlap did not differ significantly from expectation (23 versus 15.2; *P* = 0.082). Most of the remaining overlaps lay in single-exon models or in models named after the donor gene, where the annotation is likely to derive from the insertion itself. dcNUMTs appeared ten times enriched (17 versus 1.7), but most of these were nuclear copies of the plastid gene *atpA* (Supplementary Note S3), mostly annotated as hypothetical proteins, and three were *sdh4* insertions in *Populus* and *Salix*, which are also supported by junction-spanning transcripts (Table 3).

**Table 3:** dcNUxT loci with junction-spanning read support. *j*_5_, *j*_3_: reads spanning the upstream and downstream insertion boundary, requiring *≥*10 bp of aligned sequence on each side and mapping quality *≥*20. Flank: mean depth over 300 bp either side. Inside: mean depth over the insertion, shown for context only, since organellar transcript reads align there.

| Species | Donor | *j*<sub>5</sub> | *j*<sub>3</sub> | Flank 5′ | Flank 3′ | Inside |
|---|---|---|---|---|---|---|
| *Citrus × aurantiifolia* | *rpl22* | 2534 | 2135 | 1068.1 | 1848.7 | 3149.8 |
| *Salix udensis* | *sdh4* | 653 | 1065 | 240.2 | 974.5 | 910.3 |
| *Morella rubra* | *rpl16* | 621 | 735 | 185.6 | 256.3 | 861.0 |
| *Juglans regia* | *rpl16* | 460 | 480 | 283.7 | 186.6 | 591.7 |
| *Populus tomentosa* | *sdh4* | 210 | 177 | 112.5 | 154.9 | 344.8 |
| *Populus tomentosa* | *sdh4* | 126 | 161 | 104.4 | 178.9 | 185.5 |
| *Citrus × changshan-huyou* | *rpl22* | 36 | 226 | 44.5 | 227.8 | 73.5 |
| *Phtheirospermum japonicum* | *atpA* | 10 | 11 | 47.9 | 17.8 | 41.0 |
| *Diplodiscus trichospermus* | *rpoA* | 19 | 11 | 31.4 | 30.3 | 24.7 |

#### Nuclear transcription is supported at only a small number of loci

We therefore used RNA-seq reads spanning the boundaries between insertions and their nuclear flanks as a more direct test of transcription from the nuclear locus. Junction-spanning reads were detected for nine entries at eight loci across 24 species tested, representing five independent integrations, since some loci are shared between related species (Table 3). Because many remaining loci lacked sufficient flanking coverage, absence of junction-spanning reads cannot generally be interpreted as absence of transcription. The supported loci therefore provide a lower bound on transcriptionally supported nuclear recruitment. Two of them were also constrained in the host reading frame. The *rpl16* insertion of *Juglans regia* is also present in the orthologous host gene of three other Fagales in our data set (*Morella rubra*, *Betula pendula* and *Quercus variabilis*), and the inserted region evolved under constraint in each comparison (*ω* = 0.12–0.20, *P ≤* 2.2 *×* 10*^−^*^6^), consistent with a single integration retained across Fagales. The *Citrus rpl22* insertion was likewise constrained (*ω* = 0.20, *P* = 0.0022). In contrast, the *sdh4* insertion shared by *Salix* and *Populus* is supported by junction-spanning reads but showed no constraint in the nuclear frame (*ω* = 0.84 and 1.06), although transfer of *sdh4* to the nucleus has been documented in *Populus* (Choi et al. 2006).

#### Non-host similarity identifies few credible alternative origins

We additionally tested whether divergent coding-derived insertions could instead reflect organellar sequence from a non-host lineage. High-confidence non-host matches (*≥*95% identity to the organelle genome of another species and at least 5 percentage points closer to it than to the host’s own) were identified for 57 of 1,164 dcNUPTs and 16 of 148 dcNUMTs. Most lay on contigs composed largely of organellar sequence, consistent with organellar sequence retained in the assembly. After excluding these, 15 plastid-derived and seven mitochondrial candidates remained on contigs without substantial organellar similarity (Supplementary Tables S9 and S10).

None of these provided convincing evidence for transfer from another species. Four plastid candidates were most similar to a congeneric or confamilial plastome, and five were identical to the plastome of an unrelated species, which is not expected for a nuclear copy that has diverged from its own donor. All seven mitochondrial candidates were assigned to *atp1*, but they are nuclear copies of the plastid homolog *atpA*: they were 93–100% identical to the host plastome, matched the mitogenomes of related species (95–98%), most likely through plastid-derived segments in those mitogenomes, and only 73–80% identical to the host *atp1* (Supplementary Note S3). Non-host origins therefore cannot explain the pattern of constraint among diverged coding-derived insertions.

## Discussion

Across 537 angiosperm genomes, we find a marked disconnect between the extensive acquisition of organellar DNA and its contribution to nuclear gene innovation. Plastid- and mitochondrial-derived sequences are widespread, and some coding-derived insertions remain recognisable after substantial divergence, yet independent evidence that transferred sequences have become functional nuclear genes is scarce. Because angiosperm organellar genes largely share the nuclear genetic code, this contrast suggests that the availability of coding DNA does not limit the emergence of new nuclear genes; rather, the long-term consequences of transfer appear to depend on constraints operating after integration.

### Gene length shapes transfer more strongly for plastid than mitochondrial sequences

The clearest difference between the two classes concerns what is transferred rather than what happens afterwards. In both organelles, longer genes produced more nuclear insertions and were represented in more species, but the relationship was substantially stronger for plastid genes. This is consistent with donor-genome architecture: in compact, gene-dense and structurally conserved plastid genomes, gene length closely approximates the target size for transfer, whereas the large, repeat-rich and frequently rearranging mitochondrial genomes of plants may add variation through breakpoint position, recombination and repair (Palmer 1990; Smith and Keeling 2015; Gualberto and Newton 2017; Michalovova et al. 2013). The strong length effect among mitochondrial genes nevertheless indicates that target size matters in both organelles.

### Divergent donor genomes show similar post-integration fates

Despite these differences in transfer, plastid- and mitochondrial-derived coding sequences showed similar signatures of constraint. The slightly stronger constraint on dcNUMTs in pairwise comparisons was small, rested on few insertions and largely reflected nuclear copies of plastid *atpA* counted as NUMTs, and branch models identified purifying selection in nearly identical proportions (38.3% and 36.0%). Once integrated, both classes are exposed to the nuclear mutational and recombinational environment, which may erode differences associated with their origin (Richly and Leister 2004; Noutsos et al. 2005). However, constraint inferred from comparisons with organellar donors may partly reflect the history of the coding sequence before transfer. The similar proportions therefore do not establish equivalent selective pressures in the nucleus, only that contrasting donor genomes are not accompanied by comparable differences in the detectable signatures of divergent nuclear copies.

### Persistence of organellar DNA and its determinants

The abundance of recent insertions contrasts with the far smaller number of divergent copies that remain recognisable, consistent with extensive turnover through deletion, fragmentation and divergence (Richly and Leister 2004; Noutsos et al. 2005; Bock 2017). Loss of recognisable ancestry need not imply physical loss, and divergence is an imperfect proxy for age, particularly across organelles with different substitution rates. Among the copies that persist, none of the gene-level properties we examined predicted which retained detectable constraint, pointing instead to the recipient genomic context. Chen et al. (2025) proposed that NUMTs near functional elements may experience indirect constraint through background selection, particularly where recombination is low, and linked selection more generally generates substantial variation in molecular evolution (Gossmann et al. 2014; Tiley and Burleigh 2015). Such constraint would not imply that the transferred sequence itself is functional. Separating direct, linked and inherited constraint will require reliable chromosomal placement of insertions together with data on local recombination and gene density.

### Evolutionary constraint does not imply functional recruitment

Signatures of purifying selection were common among divergent coding-derived insertions, but independent evidence for functional establishment was rare. Overlap with annotated genes may indicate partial incorporation into nuclear transcriptional units but cannot demonstrate it, because the insertion itself may drive the gene prediction, especially for hypothetical proteins. Junction-spanning RNA-seq reads provide stronger evidence of transcription from the nuclear context and identified eight loci representing five independent integrations, candidate intermediates between integration and gene recruitment. Their number is not an estimate of frequency: detection depends on expression, sequencing depth and boundary coverage, and transcription alone does not establish function, which will require complete transcript structures, ideally from long-read RNA-seq, and independent functional evidence. Two ascertainment effects further limit interpretation. Restricting analyses to divergent insertions may miss recently transferred sequences that rapidly acquire a nuclear context, and requiring an intact reading frame enriches the analysed set for copies that have not decayed, so the proportion under constraint likely overestimates that among all divergent coding-derived insertions. Because both criteria apply equally to the two classes, they do not explain the similarity between them. Sequence conservation, apparent purifying selection or annotation alone should therefore not be taken as evidence of functional recruitment.

### No detectable evidence of positive selection

Neither pairwise nor branch-model analyses detected positive selection, in contrast to positively selected NUMT clusters reported in mammals and birds (Chen et al. 2025). This may reflect differences between animal and plant genomes, but also limited power: many insertions cover only part of the donor gene, leaving few informative codons, so weak or episodic selection may go undetected. The result indicates the absence of a detectable adaptive signal rather than the absence of adaptation, and does not exclude functional establishment under purifying selection.

### Barriers to innovation following DNA acquisition

In principle, recurrently acquired organellar coding DNA could follow trajectories analogous to those of gene duplicates, particularly in angiosperms, where genetic-code incompatibility is a minor obstacle. Unlike duplicates, which initially retain much of their regulatory context, transferred sequences must acquire nuclear regulatory elements, appropriate transcript processing and, for organelle-targeted products, targeting information; organelle-specific RNA editing, especially in plant mitochondria, may further separate genomic sequences from functional transcripts. Documented functional transfers show that these barriers can be overcome, but our results suggest that the continuous supply of organellar coding material does not translate into a correspondingly extensive legacy of established nuclear genes. The critical transition may thus lie not in acquiring DNA but in incorporating it into the regulatory and functional architecture of the recipient genome, a distinction that extends to horizontal gene transfer and other routes by which coding sequences enter new genomic environments.

### Assembly context limits the resolution of organellar insertions

Similarity-based detection cannot always distinguish nuclear insertions from organellar sequence retained in assemblies. Beyond sequences annotated as organelle genomes, which we excluded, many assemblies contain unannotated contigs near-identical to the organelle genome over their full length; these may be residual organellar contigs, recent unplaced insertions or both, and in some species account for most NUPT sequence. This is particularly relevant for plastid DNA, whose high copy number facilitates redundant assembly, and may contribute to the weaker phylogenetic structure of NUPT content; similar problems affect NUMTs with repetitive flanks (Chen et al. 2025). Conversely, short-read assemblies under-represent near-identical and long insertions, and plastid sequence in mitochondrial genomes can be detected as NUMTs, mainly affecting *atp1* (Supplementary Note S3). These issues chiefly affect abundance estimates and comparisons of absolute transfer between classes, and matter less for divergent coding-derived insertions, which the divergence threshold separates from current host organellar sequence. Long-read and haplotype-resolved assemblies should increasingly allow insertions to be placed in their nuclear context, so that the role of local genomic features in their persistence can be tested directly.

## Conclusion

The acquisition of genetic material does not necessarily translate into genomic innovation. Across 537 angiosperm genomes, plastid- and mitochondrial-derived DNA is extensively integrated, and some coding-derived sequences persist under detectable constraint, yet independent evidence for their establishment as functional nuclear genes is limited. Even where genetic-code compatibility removes one barrier to functional transfer, the constraints governing incorporation into the recipient genome may matter more than the supply of transferable DNA. Determining when acquired sequences become maintained components of the nuclear genome will require integrating high-quality assemblies with transcriptomic and functional evidence; the frequency of integration or persistence alone cannot reveal the evolutionary consequences of acquiring organelle DNA.

## Methods

### Data selection and collection

Angiosperm species with reference genomes from NCBI’s Genome database (available before May 1st, 2026) were selected (O’Leary et al. 2024).

Plastid and mitochondrial genomes were retrieved from the NCBI Nucleotide database (records available before May 1st, 2026)(O’Leary et al. 2024). For each species, all complete organelle records were screened. Records flagged as UNVERIFIED or lacking CDS annotation were excluded where an alternative existed. Among the rest, we preferred records whose organism matched the nuclear assembly’s organism at species level, then RefSeq records, then longer sequences. For species with multichromosomal mitogenomes, all chromosomes of a single isolate were used, preferring the longest annotated set. For ten species, the only available record was unverified or unannotated. These were retained for NUMT/NUPT detection but excluded from *K_a_/K_s_* analyses. Two species (*Tripidium arundinaceum* and *Tilia amurensis*) were excluded from downstream analyses because their available nuclear genome assemblies appeared substantially incomplete, which could bias estimates of genome size and the abundance of nuclear organelle-derived insertions.

### NUMT and NUPT identification

NUPTs and NUMTs were identified by aligning the plastid and mitochondrial genome of each species against its nuclear genome assembly with BLASTN (BLAST+ v2.12.0, word size 20) (Camacho et al. 2009), following (Chen et al. 2025; Vendrami et al. 2022). For species with multipartite mitochondrial genomes, all chromosomes were used as queries. Because the default limit of 500 reported target sequences truncated detection in fragmented assemblies, the number of target sequences was not limited (`-max_target_seqs 10`^6^). Hits shorter than 200 bp were discarded, and hits within 10 kb of one another were merged into insertion loci with bedtools (Quinlan and Hall 2010). Merged loci were used for insertion counts, sequence totals and proportions; analyses of coding sequence used the individual BLASTN hits. Sequences annotated as organelle genomes in the nuclear assemblies (mitochondrion, chloroplast or plastid; 154 species) were excluded, together with all hits on them, from this and all downstream analyses. Sequence detected by both the plastid and the mitochondrial query was recorded separately, and the fraction of each plastid genome represented in the species’ own mitochondrial genome was estimated by BLASTN of the plastid against the mitochondrial genome.

### Phylogenetic analysis

A dated phylogeny was obtained from TimeTree (Kumar et al. 2022), which contained 378 of the study species. The remaining 159 species were added manually at the position of their closest relatives: as sister to a congener at the midpoint of its terminal branch or, where no congener was present, as sister to the smallest clade containing their closest relatives (Supplementary Table S11; the tree is provided as `species_tree.nwk`). The resulting tree was ultrametric and was pruned to the 537 study species. Insertion proportions were `log`_10_-transformed prior to phylogenetic analyses.

Phylogenetic signal in NUMT and NUPT proportion, and in the `log`_10_ ratio of NUPT to NUMT proportion, was quantified using Blomberg’s *K* and Pagel’s *λ* (Revell 2012). Relationships between insertion abundance and genomic predictors were assessed using phylogenetic generalized least-squares (PGLS) models with a Pagel correlation structure. Slopes of absolute insertion length on genome size were additionally tested against isometry (slope = 1). The association between NUPT proportion and plastid genome size was repeated excluding six parasitic species (*Cuscuta australis*, *C. campestris*, *C. epithymum*, *C. europaea*, *Orobanche gracilis* and *Striga asiatica*). Further details of the phylogenetic analyses are given in Supplementary Note S5.

To assess whether assembly quality could account for phylogenetic patterns in insertion content, scaffold N50, scaffold number, and the proportion of assembly length contained in the ten largest scaffolds were calculated from genome FASTA files. These measures were incorporated into PGLS models, and analyses were repeated using chromosome-scale assemblies. Further model-comparison analyses separating phylogenetic and assembly-contiguity effects are described in the Supplementary Note S6.

### Coding and divergent coding insertions

To identify coding NUPTs and NUMTs (cNUPTs and cNUMTs), NUPT and NUMT fragments were screened for coding potential using six-frame translations generated with EMBOSS transeq v6.5.7 (Rice et al. 2000). Fragments containing an open reading frame of at least 90 bp were retained and compared, using BLASTN (percent identity *≥* 70%, query coverage *≥* 50%, *e*-value *<* 10*^−^*^5^), against the protein-coding genes of the corresponding species’ own plastid genome (for NUPTs) or mitochondrial genome (for NUMTs). For each retained fragment, candidate gene matches and their reverse complements (generated with EMBOSS revseq) were aligned to the corresponding organelle gene with MAFFT v7.490 (Katoh and Standley 2013). Alignments containing internal gaps in the coding (gene) sequence, or with a fragment sequence disrupted by an internal stop codon upon translation, were discarded. Retained alignments were trimmed to the region of fragment coverage and corrected to a length divisible by three. Where one nuclear locus aligned to more than one organelle gene copy or annotation, or produced overlapping alignments to the same gene (*≥*80% reciprocal overlap), it was counted once, under the conventional gene name. Fragments matching open reading frames without a gene name were counted as coding sequence but, because such reading frames cannot be matched across species, were excluded from gene-level analyses, clustering and branch models.

Nonsynonymous (*K_a_*) and synonymous (*K_s_*) substitution rates were estimated for each retained fragment–gene pair using `KaKs_Calculator 2.0` (Wang et al. 2010) with the LWL model (Li 1993). NUPT pairs were analysed under the bacterial/plant plastid genetic code (NCBI translation table 11); NUMT pairs were analysed under the standard genetic code (NCBI translation table 1). Statistical support for *K_a_/K_s_* differing from one was assessed for each pair using `KaKs_Calculator 2.0`’s built-in Fisher’s exact test on the underlying synonymous and nonsynonymous substitution counts. Resulting *p*-values were corrected for multiple testing using the Benjamini–Hochberg procedure (Benjamini and Hochberg 1995), applied separately to the NUPT and NUMT sets after collapsing identical copies within species. NUPTs and NUMTs with at least one coding gene match and *K_s_ >* 0.1 were classified as dcNUPTs and dcNUMTs, respectively.

### Gene-level analyses

For each organellar gene we counted coding insertions, contributing species, diverged insertions and diverged insertions under significant constraint. Gene length was the mean annotated length of the gene across the study species, calculated separately for plastid and mitochondrial genomes. Associations between gene length and insertion counts were tested with Spearman correlations across genes with at least five coding insertions and compared between organelles using Fisher’s *r*-to-*z* transformation. To test whether genes transferred more often than expected from their length were more often retained, we regressed `log`_10_ insertion count on `log`_10_ gene length and correlated the residuals with the proportion of diverged insertions under significant constraint, for genes with at least three diverged insertions, assessing significance with 10,000 permutations. Plastid gene names present in mitochondrial annotations were excluded from the mitochondrial tests.

### Clustering of diverged coding insertions

We grouped diverged coding insertions of shared origin into clusters following Chen et al. (2025). For each organellar gene, we aligned all dcNUxTs across species with MAFFT v7.490 (Katoh and Standley 2013) and extracted every pairwise comparison, retaining columns free of gaps in that particular pair. We estimated synonymous divergence between pairs with `KaKs_Calculator` 2.0 (Wang et al. 2010) using the LWL model (Li 1993). We treated two sequences as sharing an origin if their pairwise *K_S_* was below 0.1 and neither was *≥*98% identical to any sequence in the corresponding organellar reference database. We then grouped linked sequences into clusters by connected components and retained unlinked sequences as singletons. Identical sequences within a species were collapsed to a single representative before clustering.

### Selection on diverged coding insertions

For each cluster and singleton, we constructed a background alignment from the corresponding organellar gene across all reference accessions. We discarded sequences shorter than 80% of the median ungapped length and aligned the remainder as proteins with MAFFT. We then added each cluster or singleton to its background alignment using MAFFT `–add` and inferred a gene tree with IQ-TREE 2 (Minh et al. 2020) under the LG substitution model (Le and Gascuel 2008).

Following Chen et al. (2025), we extracted subtrees comprising the clade containing the focal insertions plus three hierarchical levels above it. We resolved any remaining multifurcations arbitrarily into bifurcations joined by zero-length branches, as `codeml` requires a bifurcating tree. We excluded subtrees containing fewer than three taxa as uninformative, and those whose smallest clade containing the insertions plus background exceeded 50 taxa as computationally intractable. We pruned protein alignments and their corresponding nucleotide sequences to the taxa present in each subtree and converted them to codon alignments with `pal2nal` (Suyama et al. 2006), using NCBI translation table 11 for NUPTs and table 1 for NUMTs. Clusters and singletons in which no sequence could be translated without an internal stop codon were not tested (Supplementary Note S4).

We assessed selection with `codeml` from PAML v4.10.10 (Yang 2007) under a branch model (`model` = 2, `NSsites` = 0, `icode` = 0). For clusters, we assigned all branches descending from the most recent common ancestor of the insertions to the foreground and left the stem branch leading to that ancestor in the background, since it spans an interval during which the sequence was still organellar. For singletons we assigned the single insertion branch to the foreground. We compared each analysis against a null model with the foreground *ω* fixed at 1 by likelihood ratio test against a *χ*^2^ distribution with one degree of freedom, and corrected the resulting *p*-values using the Benjamini–Hochberg procedure (Benjamini and Hochberg 1995), applied separately to the NUPT and NUMT sets. We classified analyses returning a foreground *ω ≥* 10 as uninformative rather than as evidence of positive selection, since such values arise when *d_S_* approaches zero and *ω* is consequently undefined rather than genuinely elevated.

Plant mitogenomes contain plastid-derived segments, so a nuclear plastid fragment can be detected as a NUMT and assigned to the most similar mitochondrial gene. To test for this, each *atp1* dcNUMT (the gene contributing most dcNUMTs) was compared with the host plastome and with the host *atp1* using BLASTN and assigned to whichever it matched more closely; the two groups were clearly separated (93–100% identity to the plastome versus 73–81% to *atp1*), and the pairwise and branch-model comparisons were repeated without the plastid-derived copies.

Proportions of insertions with *K_a_/K_s_* or *ω* significantly below one were compared between dcNUPTs and dcNUMTs with Fisher’s exact test, and *K_a_/K_s_* distributions with two-sided Mann–Whitney *U* tests, with the rank-biserial correlation as effect size.

### Genomic context of dcNUxTs

We determined the genomic context of each dcNUxT by intersecting fragment coordinates with the annotation of the corresponding assembly. Gene annotation was available for 117 assemblies containing dcNUxTs, covering 476 of the 1,337 unique dcNUxTs (424 dcNUPTs, 52 dcNUMTs). Fragment coordinates were recovered from the alignment identifiers by reconstructing the interval-to-filename mapping used during codon alignment, and identical intervals arising from multiple BLASTN high-scoring pairs against the same donor gene were collapsed before analysis.

Each locus was assigned to one class by precedence: CDS, exon (including untranslated regions), intronic, pseudogene, or intergenic. We required at least 50% of the fragment to lie within a feature. We used `exon` and `CDS` features rather than `mRNA`, because `mRNA` features span introns and intersecting against them assigns intronic insertions to the exonic class.

To establish expected frequencies we permuted each locus 1,000 times within its own scaffold, preserving fragment length, and recomputed the classification. Restricting permutation to the originating scaffold controls for the non-uniform distribution of dcNUxTs across scaffolds. Loci on scaffolds no longer than the insertion itself could not be repositioned and were excluded from this test (54 dcNUPTs, 45 of them on short contigs of *Stylosanthes scabra*, and eight dcNUMTs, fragments of one open reading frame on contigs of at most 236 bp in *Eruca vesicaria*). The test was repeated without loci on scaffolds whose annotation also contains organellar genes, because on such scaffolds an insertion can overlap an organellar rather than a nuclear gene model. We report observed counts against the permuted mean and a two-sided empirical *P*-value, calculated as the proportion of replicates at least as extreme as the observation.

### Distinguishing annotation from independent evidence

Overlap with an annotated feature is not by itself evidence of function. Gene prediction pipelines that use protein homology as evidence annotate an intact organellar open reading frame as a protein-coding gene, so an insertion can generate the annotation it appears to occupy. For each locus falling inside a gene we therefore recorded the exon count of the longest host transcript, the fraction of the host gene span occupied by the insertion, whether the host product name refers to the donor gene or its homologues, and whether the host scaffold carries organellar gene names, which identifies unplaced organellar contigs independently of scaffold length.

### Transcriptional evidence

dcNUxTs retain high nucleotide identity to their organellar donors, so reads from the organellar transcript align to them and read depth over an insertion cannot establish nuclear transcription. We therefore scored only reads spanning an insertion–flank junction.

Reads were aligned with HISAT2 (Kim et al. 2019) to the loci-bearing scaffolds together with the plastid and mitochondrial genomes of the same species. Including the organellar genomes is essential: in their absence a read from an organellar transcript has no true source in the reference, aligns to the insertion, and is assigned maximum mapping quality because it is unique within the restricted reference. Paired-end RNA-seq runs were selected per species from the Sequence Read Archive (Supplementary Table S12), restricted to libraries of 5–50 million spots. Junction-spanning reads were counted as alignments covering an insertion boundary with at least 10 bp on each side and mapping quality *≥* 20, requiring the boundary to fall within an aligned CIGAR block so that reads splicing across the insertion are excluded.

We required the sequence defining each junction to have no BLASTN similarity to the plastid or mitochondrial genome of the same species, since an insertion nested within a larger organellar block has no nuclear boundary at the scored coordinate. Mean depth over 300 bp of flanking sequence is reported alongside junction counts; an absence of junction-spanning reads is informative only where the surrounding region is sequenced. Coverage profiles were inspected but not used as an exclusion criterion, because compact single-exon genes produce abrupt coverage boundaries that are indistinguishable by shape from alignment artefacts.

### Selection in the nuclear reading frame

*K_a_/K_s_* between a dcNUxT and its organellar donor measures divergence in the organellar reading frame and incorporates purifying selection acting on the donor gene, so it does not test whether the insertion is constrained in its nuclear context. For loci within a host coding sequence and shared between species, we computed *K_a_/K_s_* between the nuclear copies, in the host reading frame and under the standard genetic code.

The reference coding sequence was assembled from annotated CDS blocks with strand correction, and orthologous sequence was recovered from each comparison assembly by BLASTN using the reference CDS as query; because the query is in frame by construction, subject bases map directly onto reference codons and no frame inference is required. For divergent comparisons the discontiguous megablast task was used, as default megablast seeding does not recover alignments below approximately 90% identity.

Where an assembly is haplotype-resolved or contains additional copies of the donor gene, the target sequence was specified explicitly, since the highest-scoring alignment is frequently to an alternative haplotype or to an unrelated insertion of the same donor gene.

Codons were partitioned by whether the corresponding reference bases lie within the insertion, and *K_a_*, *K_s_* and *K_a_/K_s_* were computed for each partition with KaKs_Calculator 2.0 (Wang et al. 2010) under the YN model (Yang and Nielsen 2000). Codons with gaps, ambiguous bases or stop codons in either sequence were excluded. Because both partitions derive from one gene in one pairwise comparison, synonymous divergence is expected to be comparable between them; we report the ratio of partition-wise Ks values and of raw divergence per codon as internal controls on alignment quality, together with the observed number of synonymous and nonsynonymous differences, and treat estimates based on fewer than five synonymous differences as uninformative.

### Identification and classification of non-host organellar insertions

A dcNUxT is expected to derive from the organelle genome of its own species. To test whether any instead resembled the organelle genome of a different species, each dcNUxT (*K_S_ >* 0.1) was extracted from its gene–fragment alignment and compared against two references: a pooled database of published organelle genomes, and its own species’ organelle genome.

Candidate NUPTs were screened against a plastid reference database of 78,890 complete plastid genomes spanning diverse algal and plant lineages, including Rhodophyta, Glaucophyta, Stramenopiles, Alveolata, Haptophyta, Cryptophyta, Euglenozoa, and green plant (Viridiplantae) plastids (records available before 27th of May 2026). Candidate NUMTs were screened against a corresponding database of 12,296 plant mitochondrial genomes (records available before 20th of November 2025). Searches used BLASTN (Camacho et al. 2009) with `-task dc-megablast`, *E ≤* 10*^−^*^10^, up to 500 subject sequences and one HSP per subject, and the best hit per query was retained on bit score. Queries shorter than 200 bp were excluded, as identity estimated over a short alignment is too imprecise to support discrimination of a few percentage points; this removed 21 of 1,185 dcNUPTs and 4 of 152 dcNUMTs. Hits covering less than 80% of the query were discarded for the same reason.

Host identity was measured by a separate BLASTN search of every query against its own species’ organelle genome (-subject), under identical task, *E*-value and coverage settings, because the pooled database can omit the host sequence from the top-ranked hits for highly conserved genes.

Sequences were classified as host-derived organellar insertions, non-host hits, or high-confidence non-host candidates, the last requiring *≥*95% identity to the non-host genome and a margin of *≥*5 percentage points over the measured host identity. Both thresholds follow Chen et al. (2025), allowing direct comparison with their analysis of vertebrate dcNUMTs.

Because organelle genomes are routinely assembled and deposited alongside nuclear sequence, high-confidence candidates were assessed for the organellar composition of the contig on which they lie. Each candidate contig was searched against the corresponding organelle database and the proportion of its length covered by merged hit intervals recorded; contigs longer than 300 kb, which exceeds the size of angiosperm plastid genomes, were treated as nuclear without further testing; all mitochondrial candidates on such contigs lay on contigs longer than the host mitogenome. Plastid candidate contigs separated into two groups (organellar fraction 0.00–0.05 or 0.95–1.00), and candidates in the upper group were excluded. Mitochondrial candidate contigs formed a continuum (0.28–0.97) without a natural threshold, reflecting the recombinant structure of plant mitogenomes, so all mitochondrial candidates on contigs shorter than 300 kb were excluded. All candidates are reported in full.

## Software availability

Scripts are available on GitHub (https://github.com/AureKylmanen/numt-nupt-angiosperms).

## Acknowledgements

This work was supported by the de.NBI Cloud within the German Network for Bioinformatics Infrastructure (de.NBI) and ELIXIR-DE (Forschungszentrum Jülich and W-de.NBI-001, W-de.NBI-004, W-de.NBI-008, W-de.NBI-010, W-de.NBI-013, W-de.NBI-014, W-de.NBI-016, W-de.NBI-022). We also thank the Computational Systems Biology group for their support.

## Author contributions

A.K. performed the computational analyses and contributed to data interpretation and manuscript preparation. T.I.G. conceived and supervised the study and contributed to data interpretation and manuscript preparation. Both authors revised and approved the final manuscript.

## Supplementary Material

Four data files are supplied separately, each containing more rows than is practical to typeset:

| **File** | **Contents** |
|---|---|
| Supplementary_Table_S1.xlsx | Species assembly accessions (537 species) |
| Supplementary_Table_S2.xlsx | Organelle-derived insertions per species |
| Supplementary_Table_S11.xlsx | Species added to the TimeTree phylogeny (159 species) |
| species_tree.nwk | Dated species phylogeny used in all comparative analyses |

## Supplementary Notes

### Supplementary Note S1 Sequence shared between NUPTs and NUMTs

Per species, a median of 12.8% of NUPT sequence (interquartile range 5.1–22.7%) and 9.7% of NUMT sequence (4.2–21.7%) was detected by both the plastid and the mitochondrial query. This shared fraction closely tracked the fraction of the plastid genome represented in the species’ own mitochondrial genome (median 13%, range 0.5–100%; Spearman *ρ* = 0.95, *P <* 10*^−^*^15^). In 22 species the mitochondrial reference contained segments of *≥*10 kb near-identical (*≥*99.5%) to the plastid genome, covering essentially the whole plastome in two of them (*Ranunculus cassubicifolius* and *Ammopiptanthus mongolicus*); in these species NUPT and NUMT calls largely coincide. Restricting both classes to sequence detected by only one query weakened the correlation between NUPT and NUMT content (slope 0.42 versus 0.70) and made the weak association between NUPT content and plastid genome size marginal (*P* = 0.055), but did not change the direction of any comparative result (Supplementary Table S5).

### Supplementary Note S2 Assembly contiguity and phylogenetic signal results

Insertion content is measured from assemblies of varying quality, so contiguity is a candidate explanation for the phylogenetic structure reported in the main text. Contiguity is itself only weakly clade-structured (`log`_10_ scaffold N50: Pagel’s *λ* = 0.224, Blomberg’s *K* = 0.034), so quality-related noise acts largely to depress rather than to inflate estimates of phylogenetic signal.

NUMT proportion was essentially independent of contiguity (scaffold N50: *β* = *−*0.009, *P* = 0.59; fraction of the assembly in the ten largest scaffolds: *P* = 0.19), with a weak positive association with the number of scaffolds at the margin of significance (*β* = 0.032, *P* = 0.050; Supplementary Table S6). Adding contiguity to a phylogenetic model of NUMT content did not improve fit (ΔAIC = +0.6), whereas phylogeny improved fit substantially after conditioning on contiguity (ΔAIC = *−*108.9). NUMT *λ* was unchanged by conditioning on contiguity (0.785 to 0.804) and remained high in chromosome-scale assemblies (0.756 at N50 *≥* 1 Mb, *n* = 484; 0.703 at N50 *≥* 10 Mb, *n* = 451).

NUPT proportion increased with the number of scaffolds (*β* = 0.045, *P* = 0.017) but was unrelated to scaffold N50 alone (*P* = 0.71); with all three measures in one model, both N50 (*β* = 0.075, *P* = 0.017) and scaffold number (*β* = 0.081, *P* = 0.002) were positively associated with NUPT content. This is consistent with fragmented assemblies retaining additional organelle-like sequence that is not annotated as organelle genome and is therefore not excluded from the main analysis. Contiguity and phylogeny explained similar, modest amounts of variation in NUPT content (ΔAIC = *−*6.4 for contiguity given phylogeny and *−*4.1 for phylogeny given contiguity). NUPT *λ* remained low after conditioning on contiguity (0.218 to 0.301) and in chromosome-scale assemblies (0.350 at N50 *≥* 1 Mb; 0.277 at N50 *≥* 10 Mb). The difference in *λ* between the two classes therefore persisted when contiguity was taken into account (0.567 in the full data set, 0.503 after conditioning on contiguity, and 0.406 and 0.426 in the chromosome-scale subsets).

Contiguity nevertheless affects the two classes unequally. The ratio of NUPT to NUMT proportion was not associated with scaffold N50 alone (*P* = 0.11), but increased with both N50 and scaffold number when these were modelled jointly (*β* = 0.067, *P* = 0.009, and *β* = 0.058, *P* = 0.005), so the balance between the two classes depends on assembly properties in more than one way.

Sequencing technology showed a related pattern. Assemblies built from short reads alone (*n* = 75) contained slightly less NUPT sequence than long-read-supported assemblies (*n* = 447; 0.74-fold, 95% CI 0.55–1.00, *P* = 0.048), whereas NUMT content did not differ (0.91-fold, 0.70–1.18, *P* = 0.47; Supplementary Table S7). Hybrid assemblies did not differ from long-read assemblies in either class (NUPT 0.87-fold, 0.68–1.10; NUMT 0.84-fold, 0.68–1.03). The NUPT difference was not significant after adjusting for scaffold N50 (0.76-fold, 0.52–1.11, *P* = 0.16) or within the 23 genera represented by both assembly types (0.89-fold, Wilcoxon signed-rank *P* = 0.11; NUMT 0.80-fold, *P* = 0.086), but persisted after excluding assemblies dominated by organelle-like scaffolds (0.73-fold, 0.59–0.90, *P* = 0.003; 0.86-fold, *P* = 0.23 after adjusting for N50). Short-read assemblies contained more insertion loci for a given genome size (NUMT 1.23-fold, *P* = 0.017; NUPT 1.18-fold, *P* = 0.059), a difference fully accounted for by their lower contiguity (1.05- and 1.01-fold after adjusting for N50), consistent with fragmentation splitting insertions into several loci.

### Supplementary Note S3 *atp1* dcNUMTs derived from plastid *atpA*

*atp1* contributes more diverged coding NUMTs than any other mitochondrial gene: 44 of the 152 unique dcNUMTs (28.9%), 39 of them under significant purifying selection. Most of these copies are not mitochondrial in origin. *atp1* and the plastid gene *atpA* encode homologous ATP-synthase *α* subunits, and plant mitogenomes often carry plastid-derived segments that include *atpA* (Wang et al. 2007; Sloan and Wu 2014). A nuclear copy of plastid *atpA* can therefore be detected through such a segment in the host mitogenome and then aligned to *atp1*, its closest mitochondrial homolog.

To test this, each *atp1* dcNUMT was compared with the host plastome and with the host *atp1*. Thirty-two of the 44 were 93–100% identical to the host plastome but only 73–81% identical to the host *atp1*, which identifies them as plastid *atpA*; the remaining 12 were 86–96% identical to the host *atp1* and are treated as mitochondrial copies (for five of them no host plastome was available for comparison). The plastid-derived copies come from a small number of lineages, notably Salicaceae (*Populus*, *Salix*), Myrtaceae (*Eucalyptus*, *Melaleuca*) and Lamiales (*Orobanche*, *Phtheirospermum*, *Salvia*, *Phlomoides*, *Oreocharis*). Because they are compared with a homolog rather than with their donor, their *K_S_* reflects divergence between *atpA* and *atp1*, and their low *K_a_/K_s_* reflects constraint on these genes in the organelles rather than in the nucleus.

The same copies account for the *atp1* signal elsewhere in the mitochondrial results. All seven retained high-confidence non-host dcNUMTs are among them; their best non-host hits are mitogenomes of related species, most likely through plastid-derived segments in those genomes. The four *atp1* clusters analysed with branch models consist entirely of them, as do six *atp1* singletons. Because they are strongly constrained, these copies account for the slightly higher proportion of dcNUMTs with *K_a_/K_s_* significantly below one: without them, 60 of 113 testable dcNUMTs had *K_a_/K_s_* significantly below one (53.1%, versus 54.1% of dcNUPTs; *P* = 0.84; *K_a_/K_s_* Mann–Whitney *P* = 0.62), and 21 of 65 remaining NUMT branch-model analyses (32.3%, versus 38.3% of NUPT analyses; *P* = 0.42).

### Supplementary Note S4 Clustering of diverged coding insertions

Clusters are formed by connected components over pairs passing a *K_S_ <* 0.1 threshold, and connectivity is transitive: a chain of pairwise links can join sequences whose direct comparison would not have passed. Cluster membership therefore does not guarantee a single integration event.

The 1,183 dcNUPTs and 142 dcNUMTs assigned to named genes formed 93 clusters and 783 singletons, and 8 clusters and 105 singletons, respectively (mean cluster size 4.2 and 4.6 sequences); six dcNUPTs that were the only diverged copy of their gene could not be aligned with others and were not clustered or tested. The largest plastid cluster illustrates the limit. It comprises 126 *ycf2* sequences spanning 89 species, and cannot represent one integration; it was excluded from the summary of cluster size for that reason. Excluding it, mean dcNUPT cluster size is 2.9 sequences across 92 clusters (268 sequences). The second-largest cluster (20 *ycf1* sequences from 12 species) is probably also joined by chaining; it was retained in this mean, which would be 2.7 without it. The dcNUMT clusters rest on few sequences, and four of the eight are *atp1* clusters made up entirely of nuclear copies of the plastid homolog *atpA* (Supplementary Note S3). Cluster membership does not distinguish one integration followed by duplication from repeated independent integration of the same gene. Of the 876 dcNUPT units, 569 (46 clusters and 523 singletons) were tested with branch models: 218 had no sequence that could be translated without an internal stop codon, 57 had subtrees exceeding 50 taxa, 24 had fewer than three taxa, six failed codon alignment and two returned no likelihood. Of the 113 dcNUMT units, 75 (7 clusters and 68 singletons) were tested.

Clusters are used only to define foreground branches for the branch-model tests, and results are reported separately for clusters and singletons in the main text so that any effect of misassignment is visible.

## Supplementary Methods

### Supplementary Note S5 Phylogenetic analyses and sensitivity tests

#### Phylogenetic signal

Phylogenetic signal was quantified using Blomberg’s *K* and Pagel’s *λ* as implemented in `phytools` (Revell 2012). Significance of Blomberg’s *K* was assessed using 1,000 randomisations of tip labels. Pagel’s *λ* was estimated by maximum likelihood and tested against both *λ* = 0 and *λ* = 1 using likelihood-ratio tests comparing the fitted model with models in which *λ* was fixed to the respective value, as implemented in `geiger` (Pennell et al. 2014).

#### Phylogenetic generalized least-squares

Phylogenetic generalized least-squares (PGLS) models were fitted using the `nlme` package (Pinheiro et al. 2025) with a Pagel correlation structure. Because the `corPagel` implementation failed to converge for several models, *λ* was profiled over a grid from 0 to 1 in increments of 0.02. For each model, the reported fit corresponds to the maximum-likelihood value of *λ*. A 95% confidence interval for *λ* was obtained from a 1.92-unit decrease in log-likelihood.

Because the estimated slopes of some relationships changed qualitatively across the plausible range of *λ*, slopes are reported together with their sensitivity to the phylogenetic correlation parameter. This sensitivity analysis was used to distinguish relationships that were robust to the assumed degree of phylogenetic covariance from those that depended strongly on the estimated value of *λ*.

### Supplementary Note S6 Assembly contiguity analyses: methods

To test whether phylogenetic structure in organelle-derived insertion content could be explained by differences in assembly quality, three measures of assembly contiguity were calculated directly from the genome FASTA files: scaffold N50, total scaffold number, and the fraction of assembly length contained in the ten largest scaffolds.

The potential contribution of assembly contiguity was assessed in three complementary ways. First, each contiguity measure was included as a covariate in PGLS models, and the resulting estimates of Pagel’s *λ* were compared with those from unadjusted models. Second, analyses were repeated after restricting the data set to chromosome-scale assemblies. Third, phylogenetic and contiguity effects were compared using Akaike information criterion (AIC) among models fitted separately and jointly with the corresponding predictors. These analyses were used to determine whether differences in assembly contiguity could account for the observed phylogenetic structure in NUMT and NUPT content.

To distinguish sequencing technology from contiguity, each assembly was classified from NCBI assembly metadata as long-read (PacBio or Oxford Nanopore), hybrid (long and short reads) or short-read. Fifteen assemblies with Sanger, linked-read, Hi-C-only or missing entries were excluded. PGLS models of `log`_10_ NUMT and NUPT merged proportion and count were fitted with technology and `log`_10_ genome size as predictors, with and without `log`_10_ scaffold N50, estimating Pagel’s *λ* by maximum likelihood and testing the technology term by likelihood ratio. Models were repeated after excluding assemblies with *>*50% of insertion sequence on organelle-dominated scaffolds. Genome-size-corrected residuals were also compared within genera containing both assembly types using Wilcoxon signed-rank tests. At the insertion level, the logit-transformed fraction of insertion sequence at *≥*99% identity and in merged insertions *≥*5 kb was modelled in the same way.

## Supplementary Figures

**Supplementary Figure S1:**
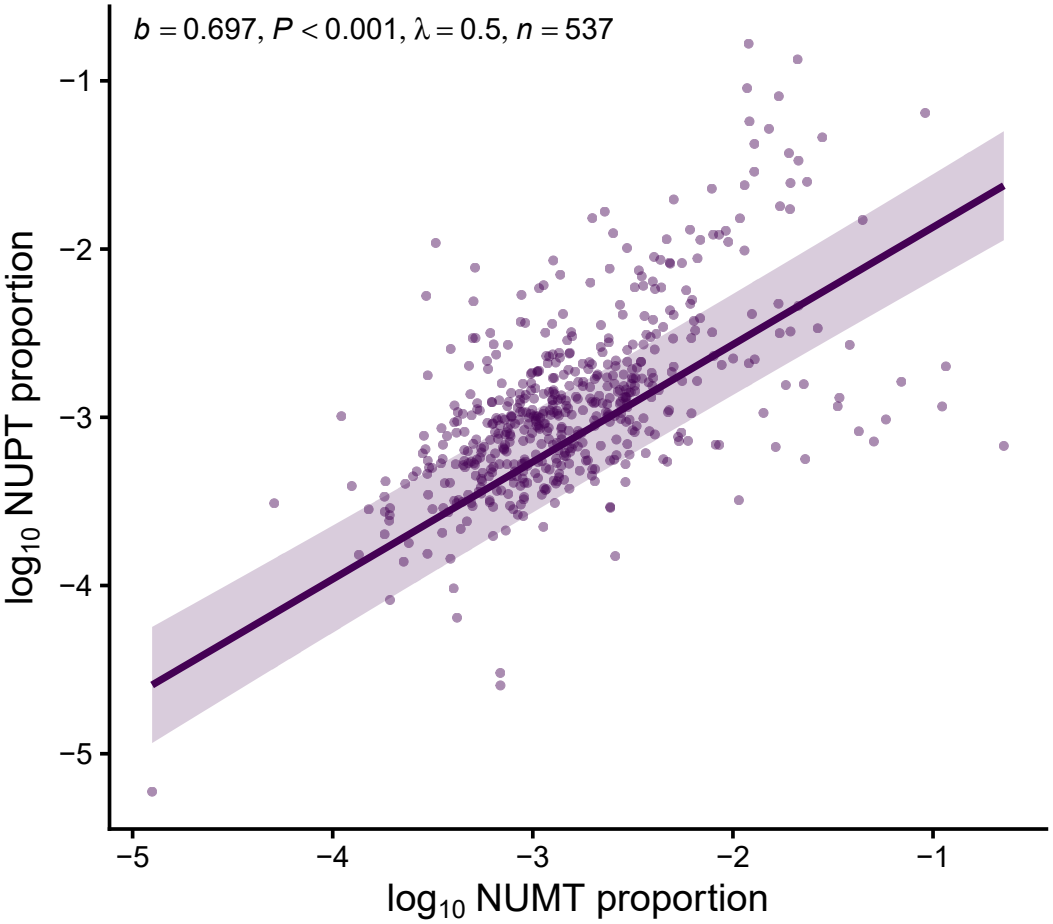
Covariation of NUPT and NUMT content. Proportion of the nuclear assembly occupied by merged NUPT against NUMT insertions, one point per species, both axes `log`_10_-scaled. The line shows the PGLS fit at the maximum-likelihood *λ* with 95% confidence band. The relationship also holds for absolute insertion length, which has no shared denominator (Supplementary Table S3).

## Supplementary Tables

**Supplementary Table S3:** Phylogenetic generalised least-squares models of insertion content across 537 species. All variables `log`_10_-transformed. *λ* was profiled on a grid from 0 to 1 in steps of 0.02; each model is reported at its maximum-likelihood *λ* with a 95% profile confidence interval (1.92 log-likelihood units). OLS gives the same model at *λ* = 0. For regressions on nuclear genome size, the slope for insertion length equals the proportion slope +1 with identical *λ* and SE.

| Response | Predictor | *n* | *λ* (95% CI) | Slope | SE | *P* | *P* (slope = 1) |
|---|---|---|---|---|---|---|---|
| NUMT proportion | genome size | 537 | 0.76 (0.62–0.86) | −0.099 | 0.067 | 0.144 | – |
| NUPT proportion | genome size | 537 | 0.16 (0.00–0.38) | −0.137 | 0.064 | 0.034 | – |
| NUMT bp | genome size | 537 | 0.76 (0.62–0.86) | 0.901 | 0.067 | 2.0 × 10<sup>−35</sup> | 0.144 |
| NUPT bp | genome size | 537 | 0.16 (0.00–0.38) | 0.863 | 0.064 | 1.6 × 10<sup>−35</sup> | 0.034 |
| NUMT proportion | mito size | 537 | 0.78 (0.64–0.86) | 0.823 | 0.115 | 3.1 × 10<sup>−12</sup> | 0.125 |
| NUPT proportion | plastid size | 537 | 0.16 (0.00–0.40) | 1.366 | 0.660 | 0.039 | 0.579 |
| NUPT proportion | plastid size (no parasites) | 531 | 0.16 (0.00–0.38) | 2.862 | 0.974 | 0.003 | 0.056 |
| NUPT proportion | NUMT proportion | 537 | 0.50 (0.32–0.64) | 0.697 | 0.036 | 1.9 × 10<sup>−64</sup> | – |
| NUPT bp | NUMT bp | 537 | 0.52 (0.36–0.66) | 0.785 | 0.032 | 2.9 × 10<sup>−90</sup> | – |
| mito size | genome size | 537 | 0.88 (0.84–0.92) | 0.007 | 0.024 | 0.780 | – |
| plastid size | genome size | 537 | 1.00<sup>*</sup> | −0.000 | 0.002 | 0.853 | – |
| NUMT bp | genome + mito size | 537 | 0.74 (0.60–0.84) | 0.893 / 0.821 | 0.064 / 0.114 | < 10<sup>−11</sup> | 0.095 / 0.118 |
| NUPT bp | genome + plastid size | 537 | 0.14 (0.00–0.36) | 0.880 / 1.190 | 0.064 / 0.661 | < 10<sup>−35</sup> / 0.072 | 0.063 / 0.774 |

**Supplementary Table S4:** Phylogenetic signal in insertion content and assembly contiguity. Blomberg’s *K* (1,000 randomisations) and Pagel’s *λ* with likelihood-ratio tests against *λ* = 0 and *λ* = 1; *n* = 537. Insertion proportions and N50 were `log`_10_-transformed.

| Trait | *K* (*P*) | *λ* | *P* (*λ* = 0) | *P* (*λ* = 1) |
|---|---|---|---|---|
| NUMT proportion | 0.367 (0.001) | 0.785 | 2.2 × 10<sup>−25</sup> | 2.7 × 10<sup>−26</sup> |
| NUPT proportion | 0.129 (0.001) | 0.218 | 0.124 | 2.4 × 10<sup>−54</sup> |
| NUPT:NUMT ratio | 0.263 (0.001) | 0.658 | 2.9 × 10<sup>−27</sup> | 1.9 × 10<sup>−62</sup> |
| Scaffold N50 | 0.034 (0.755) | 0.224 | 3.2 × 10<sup>−4</sup> | 2.4 × 10<sup>−211</sup> |

**Supplementary Table S5:** Sensitivity of comparative results to sequence shared between NUPTs and NUMTs. PGLS slope and *P* at the maximum-likelihood *λ* for three measures of insertion content: merged proportions (main analysis), union of unmerged fragments, and union of fragments after removing sequence detected by both the plastid and the mitochondrial query (exclusive). *n* = 537.

| Model | Merged | Union of fragments | Exclusive |
|---|---|---|---|
| NUMT ∼ genome size | −0.098 (*P* = 0.15) | −0.116 (*P* = 0.074) | −0.111 (*P* = 0.079) |
| NUPT ∼ genome size | −0.135 (*P* = 0.038) | −0.132 (*P* = 0.026) | −0.148 (*P* = 0.020) |
| NUMT ∼ mito size | 0.823 (*P* < 10<sup>−11</sup>) | 0.782 (*P* < 10<sup>−11</sup>) | 0.799 (*P* < 10<sup>−12</sup>) |
| NUPT ∼ plastid size | 1.366 (*P* = 0.039) | 1.397 (*P* = 0.023) | 1.264 (*P* = 0.055) |
| NUPT ∼ NUMT | 0.697 (*P* < 10<sup>−63</sup>) | 0.710 (*P* < 10<sup>−54</sup>) | 0.420 (*P* < 10<sup>−14</sup>) |
| *λ*, NUPT:NUMT ratio | 0.66 | 0.58 | 0.68 |

**Supplementary Table S6:** Assembly contiguity and insertion content. PGLS slopes (*β*) for `log`_10_ NUMT and NUPT proportion against single contiguity measures, Pagel’s *λ* before and after conditioning on all three measures and in chromosome-scale subsets, and the change in AIC when adding phylogeny or contiguity to a model already containing the other. *n* = 537 unless stated.

|  | NUMT | NUPT |
|---|---|---|
| Scaffold N50 (log<sub>10</sub>) | *β* = −0.009, *P* = 0.59 | *β* = 0.007, *P* = 0.71 |
| Number of scaffolds (log<sub>10</sub>) | *β* = 0.032, *P* = 0.050 | *β* = 0.045, *P* = 0.017 |
| Fraction in ten largest scaffolds | *β* = −0.086, *P* = 0.19 | *β* = −0.056, *P* = 0.45 |
| *λ*, unadjusted | 0.785 | 0.218 |
| *λ*, adjusted for contiguity | 0.804 | 0.301 |
| *λ*, N50 ≥ 1 Mb (*n* = 484) | 0.756 | 0.350 |
| *λ*, N50 ≥ 10 Mb (*n* = 451) | 0.703 | 0.277 |
| ΔAIC, phylogeny given contiguity | −108.9 | −4.1 |
| ΔAIC, contiguity given phylogeny | +0.6 | −6.4 |

For the NUPT:NUMT ratio, N50 alone was not significant (*P* = 0.11); with all contiguity measures, *β*_N50_ = 0.067 (*P* = 0.009) and *β*_scaffolds_ = 0.058 (*P* = 0.005).

**Supplementary Table S7:**
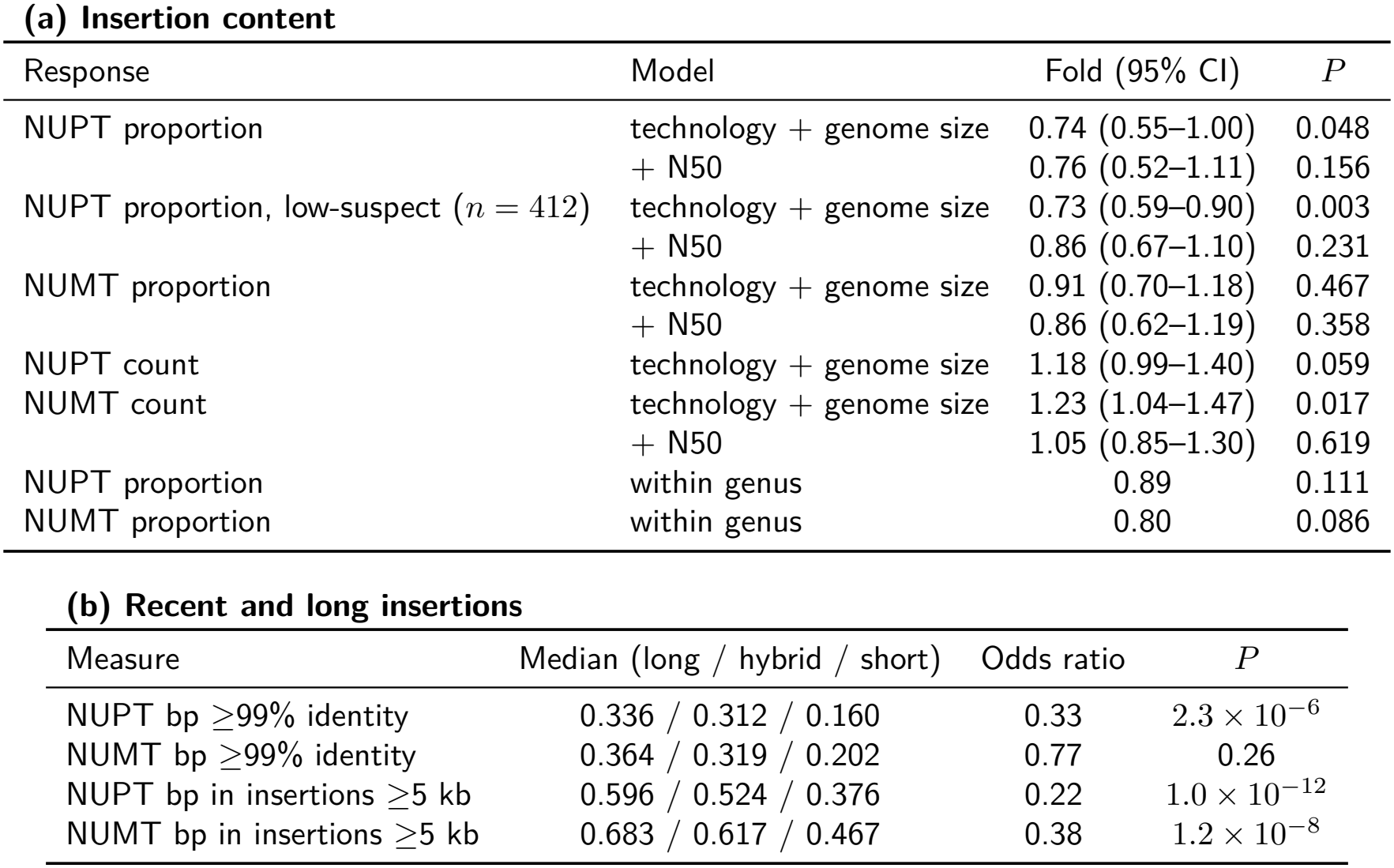
Insertion content in short-read versus long-read-supported assemblies. (a) PGLS of `log`_10_ insertion content on sequencing technology (short-read only versus long-read or hybrid) and `log`_10_ genome size, with and without `log`_10_ scaffold N50; fold differences are back-transformed coefficients for short-read assemblies (*n* = 522 unless stated). Within-genus comparisons use signed-rank tests across 23 genera containing both assembly types. (b) Fraction of insertion sequence *≥*99% identical to the donor organelle and in insertions *≥*5 kb; odds ratios for short-read assemblies from PGLS on logit-transformed fractions with genome size.

**Supplementary Table S8:** Gene-level summary of coding nuclear insertions of plastid (cNUPT) and mitochondrial (cNUMT) origin. Genes are shown if at least one of their diverged insertions is under significant purifying selection. cNUxTs, coding insertions with a calculable *K_a_/K_s_*; *n* spp, species contributing them; dcNUxTs, insertions diverged from the donor organelle (*K_S_ >* 0.1); ret%, dcNUxTs as a percentage of cNUxTs; sel, dcNUxTs under significant purifying selection after Benjamini–Hochberg correction; sel%, sel as a percentage of dcNUxTs; *n* spp sel, species contributing them; aln len, mean aligned length of the insertions (bp); gene len, mean annotated length of the gene in the plastid or mitochondrial genomes, respectively, of the study species (bp). Counts derive from insertions that retained a detectable open reading frame, so genes transferring without yielding a recognisable coding fragment are under-represented. ^a^Plastid-derived sequence annotated in a mitochondrial genome; excluded from gene-level tests. ^b^32 of the 44 dcNUMTs assigned to *atp1* are nuclear copies of the plastid homolog *atpA* (Supplementary Note S3).

| **Gene** | **cNUxTs** | ***n* spp** | **dcNUxTs** | **ret%** | **sel** | **sel%** | ***n* spp sel** | **aln len** | **gene len** |
|---|---|---|---|---|---|---|---|---|---|
| **Plastid-derived (cNUPTs)** |  |  |  |  |  |  |  |  |  |
| *ycf2* | 2268 | 379 | 262 | 11.6 | 150 | 57.3 | 102 | 363 | 6601 |
| *ycf1* | 921 | 243 | 91 | 9.9 | 57 | 62.6 | 27 | 301 | 5180 |
| *rpoB* | 653 | 271 | 84 | 12.9 | 51 | 60.7 | 36 | 333 | 3201 |
| *atpA* | 385 | 155 | 64 | 16.6 | 37 | 57.8 | 30 | 338 | 1524 |
| *rpoC2* | 869 | 274 | 76 | 8.7 | 36 | 47.4 | 31 | 307 | 4176 |
| *psaA* | 459 | 182 | 51 | 11.1 | 31 | 60.8 | 23 | 357 | 2253 |
| *atpB* | 320 | 156 | 40 | 12.5 | 22 | 55.0 | 16 | 307 | 1493 |
| *psaB* | 477 | 198 | 31 | 6.5 | 18 | 58.1 | 15 | 355 | 2205 |
| *psbB* | 380 | 157 | 36 | 9.5 | 17 | 47.2 | 15 | 311 | 1527 |
| *rbcL* | 309 | 144 | 30 | 9.7 | 17 | 56.7 | 16 | 302 | 1436 |
| *ndhF* | 441 | 163 | 30 | 6.8 | 14 | 46.7 | 11 | 308 | 2224 |
| *rpoC1* | 329 | 136 | 26 | 7.9 | 13 | 50.0 | 12 | 306 | 2055 |
| *petA* | 146 | 80 | 22 | 15.1 | 13 | 59.1 | 10 | 281 | 963 |
| *ndhD* | 270 | 132 | 20 | 7.4 | 13 | 65.0 | 13 | 288 | 1494 |
| *psbC* | 322 | 146 | 29 | 9.0 | 12 | 41.4 | 12 | 286 | 1421 |
| *accD* | 223 | 105 | 27 | 12.1 | 12 | 44.4 | 12 | 333 | 1483 |
| *ndhB* | 384 | 173 | 32 | 8.3 | 11 | 34.4 | 10 | 279 | 1522 |
| *matK* | 232 | 112 | 17 | 7.3 | 10 | 58.8 | 10 | 290 | 1523 |
| *psbD* | 186 | 112 | 15 | 8.1 | 9 | 60.0 | 9 | 302 | 1061 |
| *ndhA* | 115 | 66 | 15 | 13.0 | 9 | 60.0 | 5 | 254 | 1090 |
| *cemA* | 105 | 71 | 12 | 11.4 | 9 | 75.0 | 9 | 280 | 689 |
| *ndhH* | 174 | 84 | 10 | 5.7 | 8 | 80.0 | 5 | 269 | 1181 |
| *petB* | 82 | 51 | 9 | 11.0 | 7 | 77.8 | 7 | 277 | 650 |
| *psbA* | 164 | 100 | 24 | 14.6 | 6 | 25.0 | 6 | 314 | 1062 |
| *ccsA* | 124 | 75 | 9 | 7.3 | 6 | 66.7 | 6 | 276 | 963 |
| *rpoA* | 178 | 87 | 11 | 6.2 | 5 | 45.5 | 5 | 272 | 1003 |
| *ndhG* | 69 | 50 | 9 | 13.0 | 5 | 55.6 | 5 | 260 | 532 |
| *rpl16* | 24 | 22 | 7 | 29.2 | 5 | 71.4 | 4 | 269 | 407 |
| *ndhK* | 117 | 47 | 6 | 5.1 | 5 | 83.3 | 5 | 288 | 702 |
| *rpl2* | 106 | 68 | 14 | 13.2 | 4 | 28.6 | 4 | 251 | 826 |
| **Gene** | **cNUxTs** | ***n* spp** | **dcNUxTs** | **ret%** | **sel** | **sel%** | ***n* spp sel** | **aln len** | **gene len** |
| *rpl22* | 30 | 29 | 9 | 30.0 | 4 | 44.4 | 4 | 264 | 446 |
| *rps2* | 80 | 48 | 7 | 8.8 | 3 | 42.9 | 3 | 280 | 710 |
| *rps3* | 65 | 54 | 5 | 7.7 | 3 | 60.0 | 3 | 265 | 661 |
| *atpI* | 134 | 75 | 8 | 6.0 | 2 | 25.0 | 2 | 265 | 744 |
| *ndhE* | 15 | 10 | 4 | 26.7 | 2 | 50.0 | 2 | 232 | 305 |
| *ycf4* | 34 | 25 | 2 | 5.9 | 2 | 100.0 | 2 | 262 | 558 |
| *rps14* | 19 | 9 | 2 | 10.5 | 2 | 100.0 | 2 | 216 | 304 |
| *rpl20* | 12 | 10 | 2 | 16.7 | 2 | 100.0 | 2 | 248 | 366 |
| *ndhI* | 44 | 40 | 4 | 9.1 | 1 | 25.0 | 1 | 260 | 512 |
| *ndhJ* | 33 | 22 | 2 | 6.1 | 1 | 50.0 | 1 | 253 | 477 |
| *clpP* | 27 | 19 | 2 | 7.4 | 1 | 50.0 | 1 | 244 | 601 |
| *rps18* | 14 | 7 | 2 | 14.3 | 1 | 50.0 | 1 | 236 | 332 |
| *rps15* | 5 | 3 | 2 | 40.0 | 1 | 50.0 | 1 | 209 | 271 |
| *rpl23* | 14 | 12 | 1 | 7.1 | 1 | 100.0 | 1 | 237 | 280 |
| **Mitochondrial-derived (cNUMTs)** |  |  |  |  |  |  |  |  |  |
| *atp1*<sup>b</sup> | 137 | 70 | 44 | 32.1 | 39 | 88.6 | 21 | 344 | 1531 |
| *matR* | 164 | 50 | 15 | 9.1 | 10 | 66.7 | 4 | 299 | 1965 |
| *rps4* | 40 | 30 | 5 | 12.5 | 5 | 100.0 | 5 | 287 | 1019 |
| *ccmFN* | 52 | 35 | 8 | 15.4 | 4 | 50.0 | 4 | 354 | 1738 |
| *rps3* | 62 | 43 | 6 | 9.7 | 3 | 50.0 | 3 | 313 | 1666 |
| *cob* | 53 | 37 | 6 | 11.3 | 3 | 50.0 | 3 | 284 | 1182 |
| *nad4* | 35 | 30 | 4 | 11.4 | 2 | 50.0 | 2 | 276 | 1469 |
| *atp6* | 30 | 24 | 4 | 13.3 | 2 | 50.0 | 2 | 326 | 871 |
| *nad6* | 30 | 24 | 4 | 13.3 | 2 | 50.0 | 2 | 286 | 653 |
| *nad5* | 33 | 23 | 3 | 9.1 | 2 | 66.7 | 1 | 316 | 1970 |
| *ccmC* | 27 | 20 | 3 | 11.1 | 2 | 66.7 | 2 | 302 | 754 |
| *sdh4* | 10 | 8 | 3 | 30.0 | 2 | 66.7 | 1 | 326 | 399 |
| *ccmFC* | 30 | 25 | 2 | 6.7 | 2 | 100.0 | 2 | 273 | 1318 |
| *rpl2* | 6 | 6 | 2 | 33.3 | 2 | 100.0 | 2 | 314 | 1068 |
| *nad3* | 4 | 4 | 2 | 50.0 | 2 | 100.0 | 2 | 224 | 360 |
| *cox3* | 24 | 16 | 6 | 25.0 | 1 | 16.7 | 1 | 260 | 799 |
| *cox1* | 55 | 45 | 4 | 7.3 | 1 | 25.0 | 1 | 314 | 1574 |
| *nad2* | 13 | 9 | 4 | 30.8 | 1 | 25.0 | 1 | 234 | 1418 |
| *atp4* | 13 | 11 | 3 | 23.1 | 1 | 33.3 | 1 | 268 | 587 |
| *nad9* | 10 | 7 | 3 | 30.0 | 1 | 33.3 | 1 | 256 | 576 |
| *sdh3* | 5 | 4 | 2 | 40.0 | 1 | 50.0 | 1 | 233 | 344 |
| *ycf2*<sup>a</sup> | 3 | 1 | 2 | 66.7 | 1 | 50.0 | 1 | 386 | 4244 |

**Supplementary Table S9:** Classification of unique dcNUxTs by their best hit in the pooled organelle databases. Queries shorter than 200 bp were not assessed (21 dcNUPTs, 4 dcNUMTs). High-confidence non-host: best non-host hit *≥*95% identity over *≥*80% of the query and *≥*5 percentage points above the identity to the host’s own organelle genome(s).

|  | dcNUPTs |  | dcNUMTs |  |
| Category | *n* | % | *n* | % |
|---|---|---|---|---|
| Assessed (≥200 bp) | 1,164 | 100.0 | 148 | 100.0 |
| No database hit ≥95% identity | 762 | 65.5 | 100 | 67.6 |
| Best hit to host | 86 | 7.4 | 14 | 9.5 |
| Non-host, low confidence | 259 | 22.3 | 17 | 11.5 |
| Non-host, host genome without alignment | 0 | 0.0 | 1 | 0.7 |
| Non-host, high confidence | 57 | 4.9 | 16 | 10.8 |
| on organellar contigs (excluded) | 42 |  | 9 |  |
| on nuclear contigs (retained) | 15 |  | 7 |  |

*Note.* Of 1,185 unique dcNUPTs and 152 unique dcNUMTs (*K<sub>S</sub>* > 0.1), 1,164 and 148 respectively met the 200 bp minimum query length for this analysis. Scaffold composition was measured as the proportion of the scaffold covered by BLAST hits to the corresponding organelle database; plastid values were strongly bimodal (0.00–0.05 or 0.95–1.00), whereas mitochondrial values were continuous (0.28–0.97); plastid candidates with fractions of 0.95–1.00 and mitochondrial candidates on contigs shorter than 300 kb were excluded. Candidates on scaffolds with substantial organellar coverage are most parsimoniously explained as assembled organelle genomes or organellar sequence retained in the assembly rather than nuclear insertions, but this criterion is only weakly informative for short contigs, where a genuine unplaced insertion and an organellar fragment are not readily distinguished without read-depth data.

**Supplementary Table S10:** High-confidence non-host dcNUxTs on nuclear contigs. Contig: length of the nuclear contig carrying the insertion; Org.: fraction of the contig covered by organelle-database hits (–: not computed; contigs longer than 300 kb were treated as nuclear); Id. donor / Id. host: percent identity of the insertion to the best non-host organelle genome and to the host’s own organelle genome(s).

| Species | Gene | Contig (bp) | Org. | Id. donor | Id. host | Best non-host hit |
|---|---|---|---|---|---|---|
| dcNUPTs |  |  |  |  |  |  |
| *Allium sativum* | *ycf2* | 1,056,413,696 | – | 96.6 | 89.5 | *Allium obliquum* (MG670111.1) |
| *Arachis hypogaea* | *psaB* | 77,164 | 0.00 | 99.6 | 88.8 | *Stachytarpheta jamaicensis* (OP903119.1) |
| *Brasenia schreberi* | *ndhG* | 18,309,785 | – | 100.0 | 81.6 | *Ormosia hosiei* (MG813874.1) |
| *Brasenia schreberi* | *ccsA* | 22,451,962 | – | 100.0 | 87.3 | *Ormosia hosiei* (MG813874.1) |
| *Diplodiscus trichospermus* | *ycf1* | 23,210,338 | – | 95.7 | 88.4 | *Balanops pedicellata* (MN504797.1) |
| *Eriobotrya japonica* | *psaA* | 46,793,482 | – | 95.5 | 90.0 | *Alnus subcordata* (MF136516.1) |
| *Ipomoea aquatica* | *ycf2* | 34,904,262 | – | 96.0 | 88.3 | *Hevea brasiliensis* (HQ285842.1) |
| *Ipomoea batatas* | *ycf2* | 48,111,989 | – | 97.4 | 91.3 | *Bridelia tomentosa* (MW357611.1) |
| *Ipomoea triloba* | *rbcL* | 32,066,333 | – | 100.0 | 89.9 | *Spinacia oleracea* (AJ400848.1) |
| *Jatropha curcas* | *psbA* | 1,226,207 | – | 100.0 | 92.1 | *Cenchrus americanus* (KJ490012.1) |
| *Lavandula angustifolia* | *rpoC2* | 30,090,235 | – | 98.6 | 91.9 | *Lavandula dentata* (MK791204.1) |
| *Lavandula angustifolia* | *ccsA* | 34,571,546 | – | 99.6 | 93.8 | *Lavandula stoechas* (ON641264.1) |
| *Lindera aggregata* | *psbC* | 132,620,616 | – | 99.3 | 92.9 | *Phoebe cavaleriei* (MZ433402.1) |
| *Oenothera biennis* | *atpA* | 15,967 | 0.05 | 100.0 | 90.3 | *Monarda didyma* (PX394257.1) |
| *Rhodiola chrysanthemifolia* | *rpoB* | 45,559,693 | – | 99.2 | 87.5 | *Laportea bulbifera* (OL334513.1) |
| dcNUMTs |  |  |  |  |  |  |
| *Eucalyptus rudis* | *atp1* | 37,157,679 | – | 95.8 | 73.6 | *Ludwigia peploides* (PP727129.1) |
| *Melaleuca alternifolia* | *atp1* | 2,743,229 | – | 95.3 | 73.1 | *Ludwigia peploides* (PP727129.1) |
| *Oreocharis esquirolii* | *atp1* | 62,065,000 | – | 97.8 | 75.2 | *Boea hygrometrica* (JN107812.1) |
| *Orobanche gracilis* | *atp1* | 42,471,950 | – | 95.5 | 79.9 | *Hesperelaea palmeri* (KX545367.1) |
| *Phlomoides rotata* | *atp1* | 197,781,749 | – | 96.7 | 74.6 | *Castilleja paramensis* (KT959112.1) |
| *Phtheirospermum japonicum* | *atp1* | 2,097,112 | – | 96.9 | 76.4 | *Castilleja paramensis* (KT959112.1) |
| *Salvia rosmarinus* | *atp1* | 698,805 | – | 95.4 | 75.1 | *Castilleja paramensis* (KT959112.1) |

*Note.* Genes annotated \_REV in the pipeline output indicate alignment to the reverse-complemented fragment and are shown here without the suffix. All seven dcNUMTs assigned to *atp1* are nuclear copies of the plastid homolog *atpA* (Supplementary Note S3); their identity to the host plastome is 93–100%. Several candidates show 100.0% identity to a non-host organelle genome; because nuclear insertions accumulate substitutions at nuclear rather than organellar rates, exact identity to an extant organelle genome is not expected for a genuine insertion, and these are most plausibly residual organellar or residual organellar sequence retained in the assembly and not captured by the scaffold. Donors that recur across phylogenetically unrelated recipients are similarly suspect.

**Supplementary Table S12:** RNA-seq runs used to test for junction-spanning reads (24 species). Paired-end runs of 5–50 million spots were retrieved from the NCBI Sequence Read Archive.

| Species | Runs | SRA accessions |
|---|---|---|
| *Arctium lappa* | 3 | SRR17633630, SRR17633631, SRR17633632 |
| *Bienertia sinuspersici* | 3 | SRR22963771, SRR4069409, SRR4069410 |
| *Buddleja alternifolia* | 3 | SRR10305045, SRR10305056, SRR10305067 |
| *Capsicum annuum* | 3 | SRR30062033, SRR34541730, SRR8586369 |
| *Castanea mollissima* | 3 | SRR16473440, SRR16473447, SRR18392251 |
| *Citrus × aurantiifolia* | 3 | SRR11059593, SRR33459425, SRR33459436 |
| *Citrus × changshan-huyou* | 3 | SRR28430799, SRR28430800, SRR28430801 |
| *Diplodiscus trichospermus* | 3 | SRR31303937, SRR31303939, SRR31303950 |
| *Dorcoceras hygrometricum* | 3 | SRR7810034, SRR7810040, SRR7810042 |
| *Gossypium davidsonii* | 3 | SRR2132235, SRR2132236, SRR2132256 |
| *Gossypium trilobum* | 3 | SRR19505328, SRR19505329, SRR19505330 |
| *Hibiscus cannabinus* | 3 | SRR8572167, SRR9141301, SRR9163843 |
| *Jatropha curcas* | 3 | SRR12599156, SRR12599167, SRR1539206 |
| *Juglans regia* | 3 | SRR16675571, SRR16675583, SRR28799028 |
| *Lupinus albus* | 3 | SRR24121420, SRR31608526, SRR31608534 |
| *Morella rubra* | 3 | SRR16168832, SRR17036767, SRR17036772 |
| *Phlomoides rotata* | 3 | SRR27976371, SRR27976376, SRR33755368 |
| *Phtheirospermum japonicum* | 3 | DRR1059762, DRR1059763, DRR1059764 |
| *Populus tomentosa* | 3 | SRR15312644, SRR15312652, SRR3422281 |
| *Populus trichocarpa* | 3 | SRR3019723, SRR37059671, SRR6053278 |
| *Pyrus × bretschneideri* | 3 | SRR10736814, SRR10736857, SRR15129239 |
| *Rhododendron vialii* | 1 | SRR13338561 |
| *Salix udensis* | 3 | SRR18795261, SRR18795263, SRR18795267 |
| *Ziziphus jujuba* | 3 | ERR13925653, SRR30644296, SRR9089011 |

